# Rapid topsoil responses to experimental climate change

**DOI:** 10.64898/2026.11.26.769457

**Authors:** Daniel Wasner, Tom W. N. Walker, Chelsea Chisholm, Inge H.J. Althuizen, Billur Bektaş, Eoin Brodie, Paul Dijkstra, Fanny Dommanget, Brian Enquist, Sylvia Haider, Bela Hausmann, Bruce Hungate, Benjamin Koch, Susanne Lachmuth, Tamara Münkemüller, Georg Niedrist, Hanna Nomoto, Petra Pjevac, Lisa J. Rew, Andreas Richter, Rachel Rubin, Hannes Schmidt, Tim Seipel, Lorah Seltzer, Patrick Sorensen, Vigdis Vandvik, Jake Alexander

**Affiliations:** Plant Ecology, Department of Environmental Systems Science, ETH Zurich, Switzerland; NORCE Research AS and Bjerknes Centre for Climate Research, Bergen, Norway; Earth and Environmental Sciences Area, Lawrence Berkeley National Laboratory, Berkeley, CA, USA; Department of Environmental Science, Policy and Management, University of California, Berkeley, USA; Center for Ecosystem Science and Society, Department of Biological Sciences, Northern Arizona University, USA; Université Grenoble Alpes, LESSEM, INRAE, Saint-Martin-d’Hères, France; Department of Ecology and Evolutionary Biology, University of Arizona, Tucson, AZ, USA; The Santa Fe Institute, Santa Fe, NM, USA; Institute of Ecology, School of Sustainability, Leuphana University of Lüneburg, Germany; Joint Microbiome Facility of the Medical University of Vienna and the University of Vienna, Vienna, Austria; Division of Clinical Microbiology, Department of Laboratory Medicine, Medical University of Vienna, Vienna, Austria; Leibniz Centre for Agricultural Landscape Research (ZALF), Innovation Center for Agricultural System Transformation (IAT), Germany; Université Grenoble Alpes, Université Savoie Mont Blanc, CNRS, LECA, Grenoble, France; Institute for Alpine Environment, Eurac research, Bolzano/Bozen, Italy; Centre for Microbiology and Environmental Systems Science, University of Vienna, Austria; Department of Land Resources and Environmental Sciences, Montana State University, Bozeman, MT, USA; Washington State Department of Natural Resources, Olympia, WA, USA; Department of Natural Resources Science, University of Rhode Island, Kingston, USA; Department of Biological Sciences and Bjerknes Centre for Climate Research, University of Bergen, Bergen, Norway

## Abstract

Climate change alters the biological and physicochemical processes that determine soil properties and functioning. However, the capacity of soils to respond rapidly to climate change remains largely unknown. By transplanting soils and their associated vegetation in eleven regions from high to low elevation, we quantified the pace and extent of soil responses to experimental climate change within the context of natural variation across elevation. Regions varied in their geographic context, magnitude of experimental climate change, and experiment duration (6 years on average). Soil organic matter dynamics and soil physicochemistry experienced on average 33 and 32 % of the changes that were expected based on the natural variation across elevation. In contrast, soil microbial communities and organic matter characteristics responded more slowly (23 and 11 % of the change expected based on elevational differences). While there was a clear and strong overall trend, regional trajectories could be nonlinear and the magnitude and direction of responses remained strongly system-specific. Contrasting soil responsiveness among regions further suggests that climate and soil composition influence the capacity of soils to track climate change. This study underscores the capacity for rapid soil responses to climate change, with implications for soil-mediated ecosystem processes under future climate change.

**Key points:**

- We analysed eleven elevational soil turf transplant experiments to study how quickly topsoil properties can respond to experimental climate change.
- Topsoils have the capacity to respond to climate change on relatively short, decadal timescales.
- Individual response trajectories can be nonlinear and the magnitude and direction of responses are system-specific.
- Climate and soil composition appear to influence the capacity of soils to track climate change.

## 1 Introduction

Climate change is rapidly altering the biotic and abiotic conditions that govern soil formation and functioning, affecting soil structure, biotic and abiotic composition and biological processes. This has implications for the wide range of indispensable ecosystem functions that soils provide, from food production and biodiversity maintenance to carbon storage and the regulation of element and water cycles^1^. It is therefore important that we are able to predict the ability of soils to continue to perform these functions based on how soil physicochemical and biotic properties respond to warming and altered precipitation regimes ^2,3^.

Soil development consists of both slow processes like weathering and differentiation of soil horizons, many of which take centuries to millennia ^4–6^, as well as chemically and biologically rapid processes that can respond to environmental changes and alter soil functioning over periods of months to years, such as soil microbial turnover ^7–9^. Some types of soil-climate responses – such as changes in microbial communities – might thus play out more rapidly than other processes, such as alterations of soil physicochemistry. However, this is complicated by the fact that processes that respond on different timescales are often strongly intertwined. For example, potentially fast responses of soil microbial communities may be slowed in soil-plant systems because of time-lags in responses of vegetation and soil physicochemistry ^10,11^. Furthermore, short-term responses can deviate from longer term shifts that will lead to new equilibria ^12,13^. Partly due to the enormous complexity of plant-soil systems, we know remarkably little about which initial short-term soil responses might converge towards or diverge from long-term changes, and which soil properties will respond and converge quickly or slowly towards a new equilibrium.

Experimental and observational approaches resolve soil responses to climatic variation at different timescales, ranging from short-term responses (seasons to years) to long-term adjustment and legacy effects (decades to millenia) ^14–16^. Different experimental and observational approaches capture different temporal components of soil responses to climate. Climate change experiments can illuminate the pace and magnitude of soil responses to climate change ^17–19^, and are particularly well suited to study rapid responses that occur over a few years. However, they provide little information about responses over decades to centuries, including potential changes in vegetation, soil development, and weathering ^13,17,20^. Space-for-time substitutions, in contrast, harness spatial variation along environmental gradients to provide insights into differences that emerge over longer periods ^21–23^, but say little about short-term responses. Because both approaches capture different temporal components of soil-climate responses, combining them may yield complementary insights into the trajectory of soil climate responses ^24–26^.

Predicting soil responses to climate change is further complicated by the fact that soils are highly variable, depending on the prevailing climate, vegetation (itself responsive to climate change), parent material, age, and topography ^27–29^. Soil-climate responses are likely to vary with this environmental context ^30^. Most experimental climate change studies to date have focused on individual locations ^13,17,31^, while broader comparisons have often focused on individual aspects of soil functioning ^32–36^. Consequently, it remains difficult to determine which features of soil-climate responses are general across environments and which are context dependent. Approaches that combine multiple sites and multiple dimensions of soil functioning can therefore help identify the environmental contexts in which soil responses to climate change are faster, slower, or differ in magnitude or direction.

Here, we build on these complementary approaches by combining whole-community transplant experiments across elevation (e.g., as in refs ^24,37–40^) with “space-for-time” comparisons of higher vs lower elevation soils to investigate the pace and trajectory of high elevation topsoil responses to climate change (Figure 1a). Transplant experiments allow us to directly observe shorter-term changes in soil processes and properties following exposure of a higher-elevation soil to a warmer and drier climate, while lower elevation soils provide a reference for the expected longer-term changes occurring in soils that have developed under warmer and drier climates ^41^. This design can therefore potentially provide information about how rapidly, and to what extent, soils converge towards states that are associated with warmer and drier climates. Applying the approach across multiple sites additionally allows us to assess how the pace and trajectory of soil responses vary with climate and environmental context.

**Figure 1.**
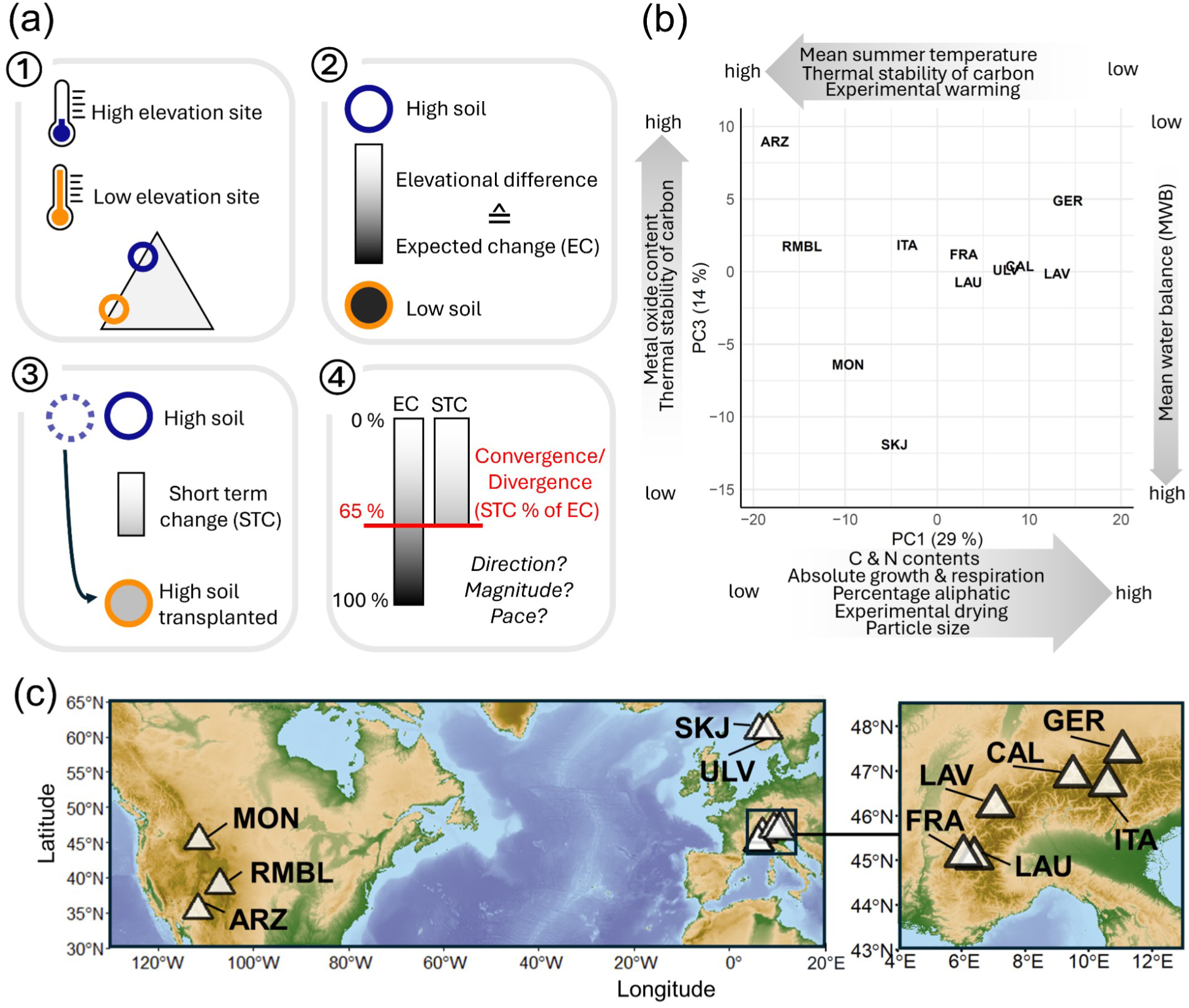
Overview of the study design and experimental setup. Panel (a) gives a conceptual summary of the study approach. ① Elevation gradients provide a space-for-time substitution, where low elevation sites are assumed to represent expected future conditions of high elevation sites as climates warm. ② Based on this assumption, elevational differences between high and low elevation soils provide predictions of expected changes in soil conditions associated with climate change (EC, presented in Figure 2). ③ Transplantation of soil from high to low elevation exposes soil systems to short-term climate change (STC). ④ Convergence of soil properties in transplants to those of soils from lower elevation sites can then be expressed as STC relative to EC (Figure 3). This allows us to investigate the direction, magnitude, and pace of soil responses to climate change. Panel (b) shows two dimensions of environmental variation (principal components) across the high elevation sites of the eleven experiments (experiment name abbreviations in Table 1). Arrows show variables with absolute loadings > 0.5 (Table S1). Panel (c) shows the locations of the experiments.

**Table 1.** Description of the eleven transplant experiments, sorted by experiment duration. For soil organic carbon (SOC) means ± S.D. across plots are given. Unless specified otherwise, data are from high elevation sites.

| **Site** | **Abbr.** | **Lat.\*** | **Long.\*** | **Duration** | **Plot size** | **Alt.** | **Δ Alt.** | **SOC** | **pH** | **Parent material** |
|  |  | **° N** | **° E** | **years** | **m<sup>2</sup>** | **m.a.s.l** | **m** | **gC kg<sup>-1</sup>** | **CaCl<sub>2</sub>** |  |
|---|---|---|---|---|---|---|---|---|---|---|
| Colorado, USA | RMBL | 38.973 | -107.049 | 1 | 0.25 | 3300 | 400 | 42.0 ± 21.4 | 6.3 | Austin Chalk and Eagle Ford Shale (Upper Cretaceous) |
| Lautaret, FR | LAU | 45.054 | 6.400 | 2 | 1.00 | 2450 | 500 | 95.5 ± 27.7 | 5.4 | Limestone (Middle Jurassic) |
| Lavey, CH | LAV | 46.216 | 7.061 | 2 | 1.00 | 2200 | 800 | 144.6 ± 31.9 | 6.5 | North Helvetic Flysch |
| Alpe Huez, FR | FRA | 45.100 | 6.055 | 4 | 0.25 | 2072 | 591 | 87.3 ± 8.2 | 5.5 | Limestone (Lower Jurassic) |
| Grainau, GER | GER | 47.441 | 11.062 | 5 | 0.25 | 1714 | 941 | 186.5 ± 28.5 | 6.8 | Limestone (Upper Triassic) |
| Montana, USA | MON | 45.305 | -111.499 | 5 | 0.25 | 2185 | 200 | 84.0 ± 20.4 | 6.4 | Intrusive rock (Tertiary) |
| Calanda, CH | CAL | 46.888 | 9.489 | 6 | 0.75 | 2000 | 600 | 109.3 ± 10.2 | 6.2 | Limestone (Malm) |
| Matsch/Mazia, IT | ITA | 46.692 | 10.592 | 8 | 0.25 | 1950 | 450 | 66.3 ± 11.2 | 6.2 | Mica/Schist (Carboniferous) |
| Skjellingahaugen, NO | SKJ | 60.934 | 6.415 | 9 | 0.06 | 1088 | 291 | 45.9 ± 11.0 | 6.0 | Clastic sandstone (Tonian) |
| Ulvhaugen, NO | ULV | 61.024 | 8.123 | 9 | 0.06 | 1208 | 393 | 131.5 ± 31.3 | 5.8 | Diamicton (Upper Pleistocene) |
| Arizona, USA | ARZ | 35.350 | -111.730 | 16 | 0.09 | 2620 | 276 | 45.9 ± 1.7 | 6.2 | Volcanic rock (Pliocene) |

\*WGS84, coordinates are given for the high site; Abbreviations: USA = United States of America, CH = Switzerland, FR = France, GER = Germany, IT = Italy, NO = Norway, Lat. = Latitude, Long. = Longitude, Alt. = Altitude.

We collected topsoils from eleven transplant experiments in subalpine and alpine ecosystems across the European Alps, the Scandes, and the Rocky Mountains, in which turfs (monoliths) were transplanted downslope into warmer and drier conditions (Figure 1b,c), and extensively characterized four dimensions of soil properties that govern soil functioning: (1) Dynamics of soil organic matter, which is a linchpin of the global carbon cycle and potential terrestrial climate feedbacks ^42,43^ (2) Qualitative characteristics of organic matter, such as chemical composition and mineral protection, which can co-determine the fate of organic matter in soils ^44,45^. (3) Aspects of the composition and function of the soil microbial communities, which drive large parts of soil element cycles catalyzing soil biogeochemical cycles, regulating organic matter formation, soil structure and plant nutrient availability ^46–48^. (4) Soil physicochemistry, which defines the immediate environment for biota and shapes the chemical reactivity of abiotic soil components ^1,49,50^. We first investigated differences between higher and lower elevation sites within each region, which we considered to represent the expected soil-climate response over longer timescales. Second, we explored the direction, magnitude and pace of short-term soil-climate responses in the transplanted turfs relative to the change expected long-term based on the variation across elevation (Figure 1a). Specifically, we asked: (1) Do high elevation topsoils have the capacity to respond rapidly to climate change? (2) Do different functional dimensions of topsoil properties respond at different rates to experimental climate change? (3) To what extent do short-term responses of soil properties to climate change converge on expected longer-term changes across elevation? (4) What can explain regional variation in the pace of soil responses to climate change?

## 2 Material and Methods

### 2.1 Description of experiments

We collected data from eleven transplant experiments along elevation gradients to study elevational differences and experimentally induced (short-term) soil-climate responses (Table 1). In each transplant experiment, turfs (ranging from 0.06 to 1 m^2^, on average 0.38 m^2^) comprising intact plant and soil communities were extracted from a site at high elevation and transplanted to a site at lower elevation. This treatment exposed the turfs to warmer and mostly drier climates (Table 2) and allowed colonization by plant and microbial communities from the low-elevation site. High and low elevation control communities were also transplanted within their original elevation to account for disturbance effects caused by transplantation.

**Table 2.** Climate and experimentally simulated climate change in the eleven experiments. MST (mean summer temperature) and MWB (mean water balance) describe high elevation sites, and ΔMST and ΔMWB describe the difference between high and low elevation sites. Year_sim_ denotes the year when forecasted cumulative warming at the high elevation site exceeds the warming that was experimentally simulated by the transplant experiment (calculation methods are described in section 2.7).

| **Site** | **Abbr.** | **MST** | **MWB** | **ΔMST** | **ΔMWB** | **Year<sub>sim</sub>** |
|  |  | **°C** | **mm** | **°C** | **mm** |  |
|---|---|---|---|---|---|---|
| Colorado, USA | RMBL | 10.6 | 141 | 1.4 | -275 | 2050 |
| Lautaret, FR | LAU | 8.5 | 599 | 3.3 | -161 | 2034 |
| Lavey, CH | LAV | 8.4 | 832 | 6.0 | -521 | 2069 |
| Alpe Huez, FR | FRA | 11.2 | 851 | 2.4 | -323 | 2054 |
| Grainau, GER | GER | 10.1 | 1022 | 6.4 | -635 | after 2100 |
| Montana, USA | MON | 13.2 | 46 | 0.7 | -55 | 2023 |
| Calanda, CH | CAL | 9.3 | 816 | 3.2 | -368 | 2069 |
| Matsch/Mazia, IT | ITA | 9.8 | -179 | 4.1 | -261 | after 2100 |
| Skjellingahaugen, N | SKJ | 9.1 | 2626 | 2.4 | -274 | 2021 |
| Ulvhaugen, NO | ULV | 9.5 | 440 | 2.7 | -251 | 2057 |
| Arizona, USA | ARZ | 17.8 | -533 | 2.3 | -296 | 2050 |

The experiments were located across three regions: the Alps in Central Europe, the Scandes in the Scandinavian peninsula, and the Rocky Mountains in North America. Altitudes of high elevation sites ranged from 1088 m (Skjellingahaugen, Norway) to 3300 m (Colorado, USA) to and latitudes from 35 °N (Arizona, USA) to 61 °N (Ulvhaugen, Norway), yielding large variation in climatic conditions across experiments. Mean summer temperature (June, July, August; MST) of high elevation sites ranged from 8.4 °C (Lavey, Switzerland) to 17.8 °C (Arizona, USA), and mean water balance (MWB) ranged from dry (-533 mm, Arizona, USA) to wet systems (2626 mm, Skjellingahaugen, Norway). Soils were mildly acidic to neutral with a pH range from 5.4 (Lautaret, France) to 6.8 (Grainau, Germany), with variable parent material (Table 1). High and low elevation sites were situated on identical parent material in all but two cases; at Grainau, the high site was on limestone (Upper Triassic) and the low site on epiclastic sediment from the Holocene, and at Lavey the high site was on flysch and the low site on limestone (Lower Cretaceous). Soils were generally poorly developed and organic-rich; average soil organic carbon (SOC) contents in the high elevation soils ranged from 42 gC kg^-1^ (Colorado, USA) to 187 gC kg^-1^ (Grainau) (Table 1). SOC accumulation across the experiments is likely driven by an interaction of cool and moist conditions and reactivity of the mineral phase (for a detailed discussion, see Information S1).

The experiments simulated an extensive range of climate change magnitudes (Table 2). Altitudinal differences between high and low sites ranged from 200 m (Montana, USA) to 941 m (Grainau, Germany), and transplantation simulated moderate to strong warming (0.7 to 6.4 °C increase of mean summer temperature, on average 3.2 °C) and moderate to strong drying (-55 to -635 mm of mean water balance, on average -311 mm) (Montana and Grainau, respectively). Please note that this climate data is based on estimates and not on direct measurements (see method section 2.7). Changes in warming and water balance correlated significantly (P = 0.001, Pearson’s r = 0.84). Experimental duration at the time of sampling ranged from 1 to 16 years. Based on climate projections (see method section 2.7), we estimated that the experiments simulated a cumulative warming of four to five decades on average (10 to >100 years for different experiments, Year_sim_ in Table 2).

### 2.2 Soil sampling

Soils from high and low elevation controls and transplanted turfs were sampled during the growing season 2018. For soil sampling, the litter layer was removed. Composite samples were created from each turf by collecting three evenly spaced, representative subsamples down to a depth of 7 cm using a 2 cm diameter apple corer which was cleaned and sterilized with ethanol. To avoid potential artifacts through bioturbation or lateral element fluxes, samples were taken away from turf edges and any areas with disturbances. From each composite sample, 2 ml soil was mixed with 8 ml RNAlater^TM^ Stabilization Solution (Thermo Fisher Scientific) for subsequent determination of microbial community composition. All samples were kept at 4°C and shipped to Vienna, Austria for further processing immediately after sampling. Upon arrival, soils were sieved to 2 mm, and soil properties related to organic matter dynamics and microbial community composition were immediately measured for all replicates. Small aliquots (variable amounts, depending on availability of soil) of each sample were air-dried and combined to create composite samples (i.e. composite per treatment and experiment). Soil properties describing organic matter characterization and soil physicochemistry were measured on these composite samples. To assess measurement error and sample homogeneity, measurements were conducted in triplicate for all treatments of three experiments which had sufficient soil material (Arizona, USA; Calanda, Switzerland; Montana, USA). We then calculated standard deviation relative to the mean (i.e., “relative standard deviation”) for each soil property and triplicate (Table S2).

### 2.3 Organic matter dynamics

To assess whether soils contained and cycled more or less organic matter under a warmed climate (the first functional dimension of soil properties, see above), we measured total, extractable, and microbial contents of organic carbon and nitrogen, and absolute microbial growth and respiration rates. Total soil organic carbon (TOC) and total nitrogen (TN) were measured through total (dry) combustion (Vario MAX Cube, Elementar GmbH, Germany) after samples had been air-dried and acidified through fumigation with 37 % HCl to remove inorganic C. Bulk C:N ratios were calculated using the molar ratio of TOC:TN.

All other variables describing organic matter dynamics were measured after soils had been equilibrated at 10 °C for 1 week, at an average soil moisture of 43 % water holding capacity (WHC) (exact values varied across experimental sites). We used the chloroform fumigation extraction (CFE) method to quantify soil microbial C and N (modified from ^51^. Briefly, we extracted C and N from two aliquots of each soil with 1 M KCl (2 g fresh soil in 15 mL) for 1 h on a shaker. To lyse microbial cells, one aliquot was exposed to an ethanol-free CHCl_3_ saturated atmosphere in a dark desiccator for 48 h before extraction. After fumigation, the desiccator was repeatedly evacuated to remove potential residual CHCl_3_. After extraction, all samples were filtered through Whatman 40 filter paper. C and N concentrations of the KCl extracts were determined with a TOC/TN analyzer (TOC-L CPH/CPN, Shimadzu). Microbial C and N values were calculated by subtracting unfumigated from fumigated values, and values were divided by an extraction coefficient of 0.45 ^52^. Values of microbial C and N (Cmic, Nmic) as well as (unfumigated) KCl extractable C and N (extrOC, extrN) were converted to μg g^−1^ dry soil.

Potential microbial growth rates at the community level were measured based on ^18^O-H_2_O incorporation into DNA (modified after ^53,54^. We added either ^18^O-H_2_O (97 at%) or water at natural isotopic abundance to two aliquots of 400 mg soil. The added volumes were calculated to obtain an average soil moisture of 62 % of WHC during incubation. After 24 h incubation at 10°C (for comparability across soils) in sealed headspace vials, we measured CO_2_ concentrations with an infrared gas analyzer (EGM4, PP Systems). We calculated absolute microbial respiration rates (absR) throughout the incubation based on the difference in the CO_2_ concentrations between empty blank vials. Microbial growth rates were determined based on incorporating ^18^O into genomic DNA. For this, the DNA was extracted with a DNA extraction kit (FastDNA SPIN Kit for Soil, MP Biomedicals) following standard procedures, and DNA concentrations of the extracts were determined fluorometrically with a Picogreen assay (Quant-iT PicoGreen dsDNA Reagent, Life Technologies) following standard procedures. The O content and the ^18^O enrichment of the purified DNA extracts were measured with a thermochemical elemental analyzer (TC/EA, Thermo Fisher) coupled to an isotope ratio mass spectrometer (Delta V Advantage, Thermo Fisher) via a Conflo III open split system. The amount of new DNA produced over the course of the incubation (DNA _new_) was calculated as:

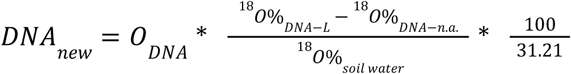

where O_DNA_ is the total amount of DNA extracted, ^18^O%_DNA-L_ and ^18^O%_DNA-n.a._ are the ^18^O enrichments in the labeled and unlabeled aliquots, respectively, and ^18^O%_soil water_ is the ^18^O enrichment of the soil water in the labeled aliquot, which was calculated based on soil water content and the volume of the added ^18^O-H_2_O. The fraction term at the end of the equation encapsulates the average oxygen mass content of DNA (31.21 %). The amount of microbial biomass produced throughout incubation was calculated assuming a constant soil-specific relationship between microbial C and the amount of DNA. For this, we divided DNA_new_ by DNA in the sample and multiplied this value with MBC, which was calculated beforehand by dividing microbial C by an extraction efficiency factor of 0.45 ^52^. The resulting absolute growth rates (absG) and absR were expressed as μg C g^-1^ h^-1^. Specific growth was calculated by dividing absolute growth rates (absG) by microbial biomass C (Cmic). CUE was calculated by dividing absolute growth rates (absG) by the sum of absG plus absolute respiration rates (absR) ^55^. Biomass-specific microbial growth rates (specG, unit: % of MBC d^-1^) and microbial carbon use efficiency (CUE, unitless) were considered properties of microbial community composition.

### 2.4 Microbial community composition and functioning

We characterized shifts in soil bacterial and fungal communities (the second functional dimension of soil properties) through DNA amplicon sequencing of phylogenetic markers (16S rRNA gene, ITS region) and dimension reduction using Non-metric MultiDimensional Scaling (NMDS). In addition, we measured mass-specific growth rates and carbon use efficiency at the community level, which are partly emergent functions of microbial community composition ^56–58^.

Soil samples for sequencing were stored in RNALater, which was removed before DNA extraction by centrifugation and washing in the sodium phosphate buffer provided in the DNA extraction kit (FastDNA^TM^ SPIN Kit for Soil, MP Biomedicals Santa Ana, USA). Extracted DNA was purified using the OneStep^TM^ PCR Inhibitor Removal Kit (Zymo Research, City, Country), quantified (Quant-iT^TM^ PicoGreen dsDNA Assay Kit; ThermoFisher, Waltham, USA) and manually normalized to 0.5 ng µL^-1^ for each individual sample. Amplicon libraries of archaeal, bacterial, and fungal communities were created with a two-step barcoding approach ^59^ using the primers 515F-806R ^60,61^ targeting the V4 region of 16S rRNA genes and ITS1F-ITS2 ^62,63^ targeting the internal transcribed spacer 1 (ITS1), respectively. Amplification conditions for archaea and bacteria (primers 515 F–806 R): 94 °C for 4 min, 25 cycles of 94 °C for 30 s, 52 °C for 30 s, and 72 °C for 45 s, followed by final elongation at 72 °C for 10 min. Amplification conditions for fungi (primers ITS1F–ITS2): 94 °C for 4 min, 25 cycles of 94 °C for 30 s, 52 °C for 30 s, and 72 °C for 45 s, followed by final elongation at 72 °C for 10 min. Sequencing was performed at the Joint Microbiome Facility of the Medical University of Vienna and the University of Vienna (JMF, project ID JMF-1903-4) via Illumina MiSeq in 2 × 300 cycle paired-end mode as described previously ^59^. Resulting datasets were deposited in the NCBI Sequence Read Archive under BioProject ID PRJNA1545671. Paired reads were demultiplexed, chimera checked and processed into amplicon sequencing variants (ASV) using DADA2 v.1.14.1 with default settings ^64^. FASTQ reads 1 and 2 were trimmed at 230/220 nt and 230/150 nt with allowed expected errors of 4/2-8 and 6/2-8 (multiple runs, thus multiple maxEE values), respectively, for ITS and 16S rRNA genes. Fungal ITS1 region and bacterial 16S rRNA gene ASVs were classified using the UNITE database v.8.2 and the SILVA database SSU Ref NR 99 release 138.1 and SINA version 1.6.1, respectively. Non-specific hits and known buffer contaminants were removed. Total ASV counts were filtered sample wise to remove taxa with less than 0.01% relative abundance (R-package “MetagMisc”), then normalised using the geometric mean of pairwise ratios (GMPR) method ^65^, whereby we set a minimum of five shared ASVs between pairs. The resulting dataset contained 11778 different bacterial ASVs, and 5178 different fungal ASVs.

We calculated Bray-Curtis dissimilarity matrices for bacteria and fungi based on normalised ASV counts ^66^. On these matrices, we conducted non-metric multidimensional scaling (NMDS) to describe microbial community composition in two dimensions for bacteria and fungi each (R-package “vegan”,^67^. Global NMDS across all experiments resulted in poor fits (stress 0.18 and 0.23, for bacteria and fungi, respectively) because microbial communities were highly dissimilar (Figure S1). We therefore calculated dissimilarities and NMDS for each experiment, resulting in fits with an average stress of 0.08 (from <0.01 to 0.16). These experiment-specific NMDS were then used for downstream calculation of ED and convergence (section 2.8). To obtain general insights into which microbial taxa might be linked to microbial community dissimilarities across all samples, we aggregated bacteria and fungi at the phylum level and conducted Spearman’s rank correlation between the relative abundances of the normalised counts of phyla and the scores of the global NMDS-dimensions (Table S3). To account for repeated testing, we applied the Benjamini-Hochberg correction for false discovery rates.

### 2.5 Organic matter characteristics

We measured a range of physicochemical characteristics of organic matter (the third functional dimension of soil properties): chemical composition based on infrared spectroscopy, thermal stability based on Rock-Eval pyrolysis, share of unprotected organic C and total N based on physical fractionation, and bulk C:N ratio.

We assessed the dominance of aliphatic groups relative to other functional groups (aliphatic%) with DRIFT spectroscopy. Milled material (<50 μm) was scanned in duplicate in the mid-infrared region (7500–600 cm^−1^, resolution 2 cm^−1^) with a Fourier transform IR (FT-IR) spectrometer with a high-throughput screening extension (HTS-XT) (Bruker Optics, Vertex 70, Germany). Spectral analysis was done as in ^68^, where a detailed description is provided. Briefly, we assigned three types of functional groups ^69^: aliphatic, carboxylic, and aromatic. We integrated peak areas of the wave number ranges with a local baseline correction for each of the three functional groups, and divided the peak area of the aliphatic functional group by the summed peak area of all three groups to obtain the relative aliphatic peak area (aliphatic%). Decreasing aliphatic% values indicate a progressing degree of SOC decomposition ^70,71^.

We conducted RockEval pyrolysis to assess thermal stability of SOC ^72^. Milled soil samples were pyrolyzed on a Rock-Eval 6 device (Vinci Technologies, France), first in an N_2_ atmosphere between 200 and 650°C, and second in an oxidized atmosphere between 400 and 850°C (both at heating rate 25°C min^−1^). Subsequently, to estimate the degree of biological transformation of SOC, the Rock-Eval I-Index was calculated as described by reference ^72^. A higher I-index value means that bulk SOC is less biologically transformed. It is important to note that both the I-index and aliphatic% values can also be affected by the qualitative characteristics of plant organic matter input.

We applied physical fractionation to quantify the proportion of organic C and total N that was not protected through strong association with minerals. We mixed 6 g dry soil with 30 ml of sodium polytungstate (SPT, density 1.6 g cm^-3^) through vortexing. After waiting 15 min, we strongly dispersed aggregates by ultrasonication with an energy input of 150 J ml^-1^ (50 Hz, 63 W, continuous for 83 seconds), corresponding to an applied sonication energy of 900 J g^-1^ dry soil. During sonication, the vials were cooled with ice. After vortexing the dispersed samples, light and heavy fractions (LF and HF) were separated through centrifugation (Sigma 3–16 KL, 30 min, 3,800 × g). The floating LF was decanted, and the HF, which remained as a residual after the decantation, was washed five times by addition of 30 ml nanopure water, vortexing, centrifugation (settings as above), and decantation, before being dried at 50°C. The dried HF was acidified through fumigation to remove inorganic C, then the organic C and total N of aliquots were quantified on an EA-IRMS (FlashSmart Elemental Analyzer coupled with a Finnigan DELTAplusXP, Thermo Fisher Scientific, Waltham, Massachusetts, USA). We estimated the percentage of unprotected organic C and total N inversely as:

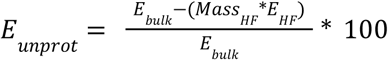

where E is either TOC or TN, E_bulk_ is the element content in bulk soil (mg E g soil^-1^), Mass_HF_ is the relative mass contribution of the HF fraction to bulk soil and E_HF_ is the fraction-specific element content (mg E g HF^-1^).

### 2.6 Soil physicochemistry

Finally, the fourth functional dimension of soil properties, soil physical and chemical variables, was measured as follows. Soil pH was determined in 0.01 M CaCl_2_ solution (soil:solution ratio of 1:5). After 10 min shaking, the samples were left for 24 h and shortly shaken before measurement in suspension with a pH meter (713 pH Meter, Metrohm, Switzerland).

To assess the contents of metal phases that are relevant for mineral organic matter stabilization, we sequentially extracted Al and Fe oxy-hydroxides using sodium-pyrophosphate (PP) to extract organo-metallic complexes and subsequently ammonium oxalate (OXA) to obtain poorly crystalline metal-oxides and short-range order minerals, modified from ^68,73,74^. In brief, we extracted 0.5 g of milled soil for 16 h on a shaker with a sodium-pyrophosphate solution at pH 10 (0.1 M Na_4_P_2_O_7_ × 10 H_2_O and 0.5 M Na_2_SO_4_), at a soil:solution ratio of 1:40. Subsequently, we centrifuged the vials (Sigma 3–16 KL, 10 min, 1,700 × g), decanted the supernatant and filtered it through Whatman 41 filter paper. The remaining soil residue was extracted after shaking for 2 h on a shaker with a 0.2 M ammonium oxalate solution at pH 3 (0.2 M (NH_4_)_2_C_2_O_4_ × H_2_O and 0.2 M C_2_H_2_O_4_ × 2 H_2_O, mixed at a ratio of 1.31:1) at a soil:solution ratio of 1:40, and in the dark. The solution was filtered through Whatman 41 filter paper, and both extracted solutions (PP and OXA) were stored at 4°C until Al and Fe were quantified using ICP-OES (5100 ICP-OES, Agilent Technologies, USA). Finally, we calculated the sum of Al and Fe in each extract for organo-metallic complexes and metal-oxides.

As a measure of Ca availability, which can be relevant for organic matter stabilization in alkaline systems ^75^, we extracted Ca with 0.1 M BaCl_2_ (soil:solution ratio of 1:6.5) for 2 h on a shaker, filtered the solution through Whatman 42 filter paper and quantified it with ICP-OES ^76^.

We determined soil texture via laser diffraction using a particle size analyser (PSA) (LS 13 320, Beckman Coulter, USA). Air-dried soil was treated for 96 h with 6 % H_2_O_2_ at 40 °C. After H_2_O_2_ treatment, the supernatant was removed by drying at 60 °C. Subsequently, the samples were vortexed and shaken for 18 h with 10 % hexametaphosphate (NaPO_3_)_6_. The resulting particle size was quantified with the PSA. Clay size contribution was calculated as a percentage of total particle volume, and size classification followed the WRB system with clay < 2 μm ^27^. In addition, we estimated the median particle size (reported as μm radius) based on the area under the curve of particle size distribution to volume.

### 2.7 Climate and parent material

Similar to a previous study across the transplant experiments ^77^, we extracted local scale climate data for each experiment from CHELSA v2.1 ^78^. To obtain mean summertime temperature (MST), we extracted the mean monthly summer temperature (June - August), averaging across the years 1988 – 2018 (i.e. 30 years before soil collection). Mean annual water balance (MWB) was calculated as the difference between monthly precipitation and monthly potential evapotranspiration, averaging the annual sums from 1988 to 2018. To capture the strength of experimentally simulated climate change, we calculated differences in MST and MWB between high and low elevation sites for each experiment (ΔMST and ΔMWB, referred to as experimental climate change).

To contextualize the magnitude of experimental warming for each of our experiments independently, we predicted in which year the high elevation sites were expected to exceed the cumulative warming equivalent to the effect of our downslope transplantation. We used MST data from CHELSA v2.1 from the first year of the experiment until 2020. For the years between 2021 and 2100, we calculated MST from CHELSA CMIP6 predictions ^79^ based on the Shared Socioeconomic Pathway (SSP) 3 for each experimental site. This scenario represents a medium-high emission scenario with a global average radiative forcing increase of 7.0 W m^-2^ between 1750 and 2100 ^80,81^. The year when cumulative warming at the high elevation site is projected to exceed the cumulative experimentally simulated warming of the transplanted soil (Year_sim_) was estimated as follows:

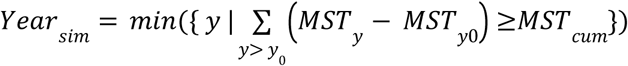

where y_0_ is the starting year of the experiment, and where experimentally simulated warming (MST_cum_) was calculated as ΔMST multiplied by experiment duration. The MST_cum_ value is a proxy for the magnitude of experimentally applied warming. The number of years between y_0_ and Year_sim_ indicates how long it will take until the high elevation sites will have experienced the same amount of cumulative warming under the SSP3-7.0 scenario. CHELSA v2.1 projections end in the year 2100, and thus, change beyond 2100 could not be estimated.

Geological information about the parent material was derived from the geological map of Switzerland (1: 500 000) for Swiss sites, from the EGDI pan-European surface geology map (1: 1 000 000) for the rest of Europe, and from the USGS geologic map (1: 2 500 000, ^82^ for sites in the USA.

### 2.8 Statistical analysis

#### Elevational differences in soil properties

We compared soil properties between high and low elevation control turfs to investigate the differences between soils that developed under warmer and drier (low elevation) as compared to cooler and wetter (high elevation) conditions. Elevational difference (ED) was calculated with a bootstrapping approach for soil properties describing organic matter dynamics and microbial communities. Bootstrapping was necessary to estimate the variation of ED, because the replicates were not paired across elevations. ED was calculated for each measured soil property and each experiment as:

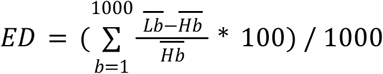

where for a given soil property and experiment, L̄_b_ and H̄_b_ are the means of random 70 % subsets across all low and high elevation replicates, respectively. We calculated the mean and standard deviation of ED across 1000 bootstrap iterations. In addition, differences between high and low elevation soils were tested for statistical significance with t-tests (P < 0.05). For soil properties describing soil physicochemistry and organic matter characterization, measurements were made on composite samples without replicates. Thus ED was simply calculated as L (observation at low elevation control) minus H (observation at high elevation control), divided by H and multiplied by 100. For these two functional dimensions we could not test statistically for differences between high and low elevation soils due to the lack of replicates. To get at least an idea how elevational differences relate to sample variability, we calculated whether the difference between high and low elevation soils was larger than the sum of the estimated standard deviations of high and low soils. To estimate standard deviations, we multiplied measured values by the average relative standard deviation (see method section 2.2). The unit of ED is the difference between low and high elevation as a percentage of high elevation.

#### Calculation of the extent of convergence

To investigate if and how fast soil properties respond to experimental climate change, we calculated short-term change (STC) resulting from transplantation to lower elevation relative to the expected change (EC) based on the difference between soils that developed at high vs low elevation. We refer to this variable as “convergence” toward an expected future state. For soil properties describing organic matter dynamics and microbial communities, convergence was calculated with a bootstrapping approach for each measured soil property and each experiment as:

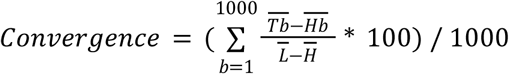

where for a given soil property and experiment, T̄_b_ and H̄_b_ are the means of random 70 % subsets across all transplanted and high elevation replicates, respectively, and H̄ and L̄ are the means across all high and low elevation replicates, respectively. We calculated mean and standard deviation of convergence across 1000 bootstrapping iterations. Measurements were made on composite samples without replicates for soil properties describing soil physicochemistry and organic matter characterization. In those cases, convergence was simply calculated as the difference between T and H, divided by the difference between L and H and multiplied by 100, where T, L and H are the observations for transplanted soils, low and high elevation, respectively. The unit of convergence is short-term change as a percentage of expected change (STC % of EC), and negative values indicate that short-term change went in the opposite direction of expected change, thus diverged from expected change.

#### Summary of convergence across related soil properties

To assess whether certain aspects of soil functioning responded more or less strongly to transplantation, we summarized the convergence of related soil properties. To this end, we calculated the geometric mean of convergence for each of the four functional dimension of soil properties (OM dynamics, microbial community, soil physicochemistry and organic matter characterization) and each experiment, weighted by expected change (EC, i.e. L̄ - H̄ from the section above). We weighted soil properties by EC because when EC is very small, large convergence values are more likely to arise from spatial heterogeneity across replicates. We reduced the influence of such outliers by weighting and choosing the geometric mean ^83^.

#### Explaining convergence across experiments

Next, we investigated whether region-specific variables could explain the extent of convergence across the eleven experiments. The factors we considered were the “starting conditions” (i.e. high elevation values) of the four functional dimensions (organic matter dynamics and characteristics, soil physicochemistry and microbial communities), as well as high elevation climate, experimentally simulated climate change, turf size, and experiment duration. The methods of this analysis are described in detail in Information S2. Briefly, we condensed variables that describe the high elevation plots into principal components (PCs) to remove covariation. We then conducted Spearman’s rank correlation to test whether each PC could explain the convergence patterns across experiments. To account for multiple testing (14 explanatory PCs for each functional dimension of soil properties), we applied the Benjamini-Hochberg correction for false discovery rates. We performed a power analysis using the R-package “pwr” ^84^ to assess the probability of overlooking existing links between convergence and predictor variables in the correlation analysis.

In addition, we used a linear mixed model (R-packages “lmerTest” ^85^ and “DHARMa” ^86^) across all data points to test if the magnitude (i.e., absolute value) of convergence was a negative function of the magnitude (i.e., absolute value) of elevational difference ED. This was based on the expectation that in cases where elevational differences are small, short-term convergence/divergence could occur more rapidly. We used experiment identity as a random effect, and assessed the homoscedasticity and normality of the residuals visually. Because the assumption of normality was violated, we first transformed convergence and then both convergence and ED with the natural logarithm prior to fitting final models.

#### Investigating whether convergence is a function of time

To assess whether convergence increased linearly with time, and at what rate, we conducted linear regression analysis between the convergence of each of the four functional dimensions and experiment duration. The experiment in Arizona (USA) emerged as a strong outlier, in terms of its substantial duration (16 years, vs. max. 9 years at the other 10 sites) and its much slower convergence over time than expected (Figure 4). To investigate the reasons for this, we conducted a principal component analysis (PCA). Briefly, we scaled and centered all variables describing high elevation conditions, climate and experimental settings (except for experiment duration) and performed PCA (R-package “psych”, ^87^). We then interpreted the characteristics of Arizona relative to the other experiments based on the scores and loadings of the principal components (Figure 1b). Based on the results of this analysis, we omitted Arizona from the linear regression analysis (open diamond in Figure 4).

All statistical analyses were performed in R-Studio using R version 4.5.1 ^88^. The map in Figure 1c was created with the R-packages “elevatr” ^89^, “terra” ^90^, “sf” ^91^ and “marmap” ^92^. The Biome Diagram in Figure S2 was created with the R-package “plotbiomes” ^93^.

## 3 Results

### 3.1 Largely consistent elevational differences in soil properties

Most soil properties showed a predominant directionality in differences (i.e. increase or decrease) between cooler and wetter (high elevation) and warmer and drier (low elevation) control soils across the eleven experiments (Figure 2). Geometric means (for absolute values, see Tables S4-S7) of C and N pools (total, extractable and microbial) as well as absolute rates of microbial growth and respiration were generally lower in low elevation soils compared to the corresponding high elevation soils (Figure 2a). Bulk organic matter tended to be more microbially transformed and decomposed at lower elevation (lower RockEval Immaturity-Index, less aliphatic groups and lower C:N ratio). In most experiments, a smaller proportion of organic matter tended to be strongly mineral protected in low elevation soils (Figure 2b). Specific microbial growth rates and carbon use efficiency (CUE) tended to be lower at lower elevations (Figure 2c). Across all experiments, low-elevation soils were particularly characterized by a higher relative abundance of bacteria from the phyla Entotheonellaeota, Latescibacterota, and NBJ-1, as compared to high-elevation soils (Figure S1, Table S3). In fungal communities, low-elevation soils were more dominated by the phyla Glomeromycota, Chytridiomycota and Olpidiomycota and, while Mucoromycota and Basidiomycota were less dominant than in high-elevation soils (Figure S1, Table S3). Despite these generally consistent effects, some regions displayed opposite trends in almost all parameters, with considerable variation in some. For example, extractable Fe, Al, and Ca contents did not change systematically despite consistent increases in soil pH at lower elevation. Similarly, clay content and median particle size did not change systematically across elevation (Figure 2d). Means and standard deviations for all bootstrapped ED values (each variable x experiment) are provided in Table S8.

**Figure 2.**
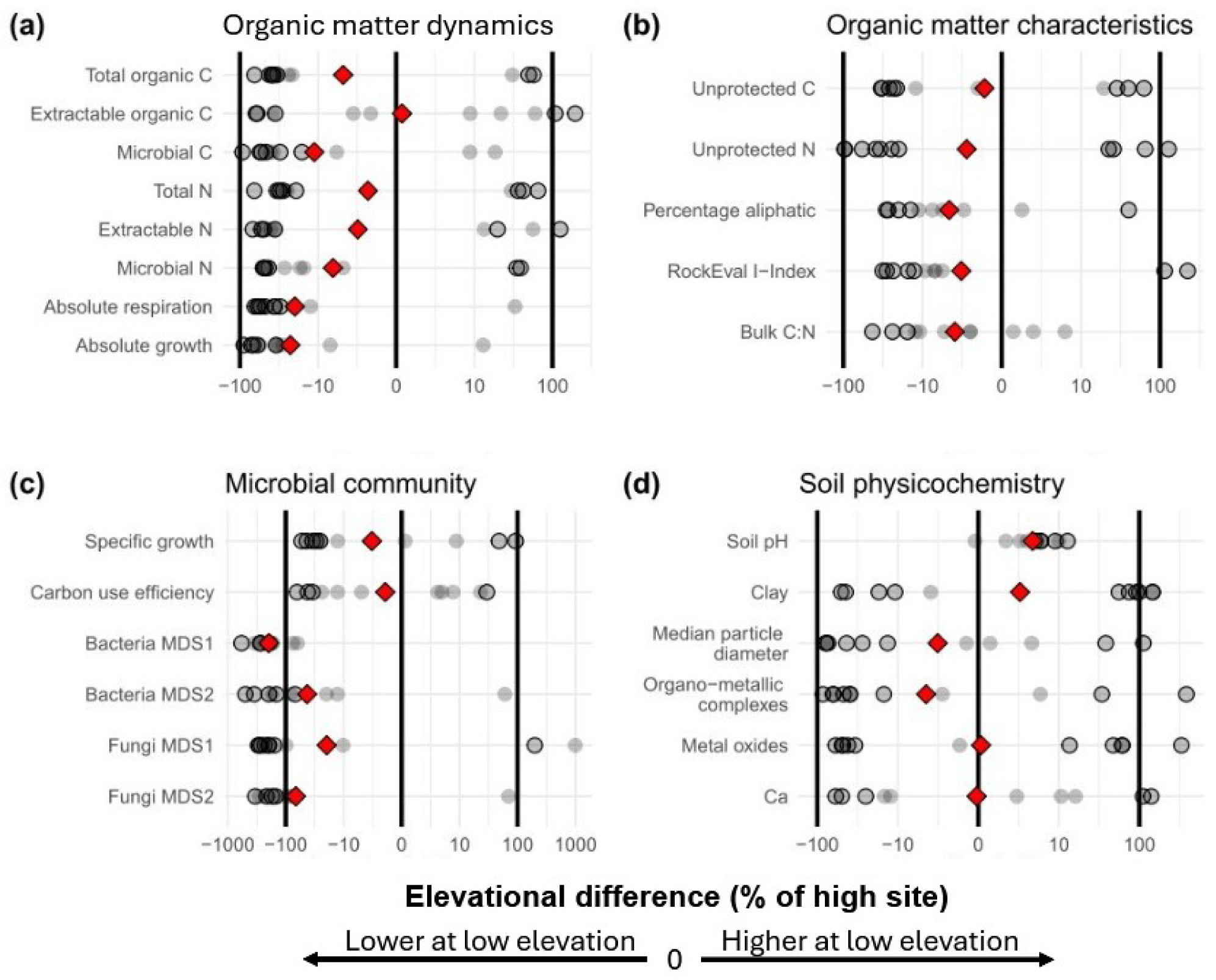
Elevational differences for all soil properties, expressed relative to the respective high elevation site. Positive or negative values indicate higher or lower values at lower elevation, respectively. Note that the directionality has no biological meaning for the MDS variables in panel c. For each soil property, grey points show the bootstrapped means of each experiment (n = 11). In addition, the geometric mean across all experiments illustrates the central tendency of elevational differences (red diamond). Black outlines around points indicate that elevational differences were statistically significant based on t-tests (panels a, c; P < 0.05) or larger than the sum of estimated standard deviations (panels b,d; see method section 2.8).

### 3.2 Most topsoil properties respond rapidly and as expected to experimental climate change

For most soil properties, short-term change (i.e., the difference between transplanted turfs and high elevation controls) generally occurred in the direction of expected change, that is mirroring the differences between the control turfs in low and high elevation sites (Figure S3). In most cases, short-term changes did not reach or exceed the expected change (i.e., < 100 % of differences between control plots), meaning that soil properties had not fully converged to low elevation controls in response to experimental climate change. The few short-term changes that exceeded expected changes were often associated with small elevational differences between experimental sites, and thus small absolute magnitudes of expected change (Figure S3, Figure S4).

The four dimensions of soil properties responded at a similar pace and to a similar extent (Figure 3). On average across the eleven experiments, organic matter dynamics converged towards expected change by 33 % (range -8 to 86 %) at the time that soil samples were collected. Soil physicochemistry had on average converged by 32 % (range -5 to 78 %), and microbial communities by 23 % (range -21 to 78 %). Organic matter characteristics converged the least, on average by 11 % (range -19 to 46 %). Notably, diverging responses (i.e., negative signs) occurred mostly in the four youngest experiments (shortest duration since transplantation). Exceptions among older experiments were Arizona (USA) and Calanda (Switzerland). Means and standard deviations for all bootstrapped convergence values (each variable and experiment combination) are provided in Table S8.

**Figure 3.**
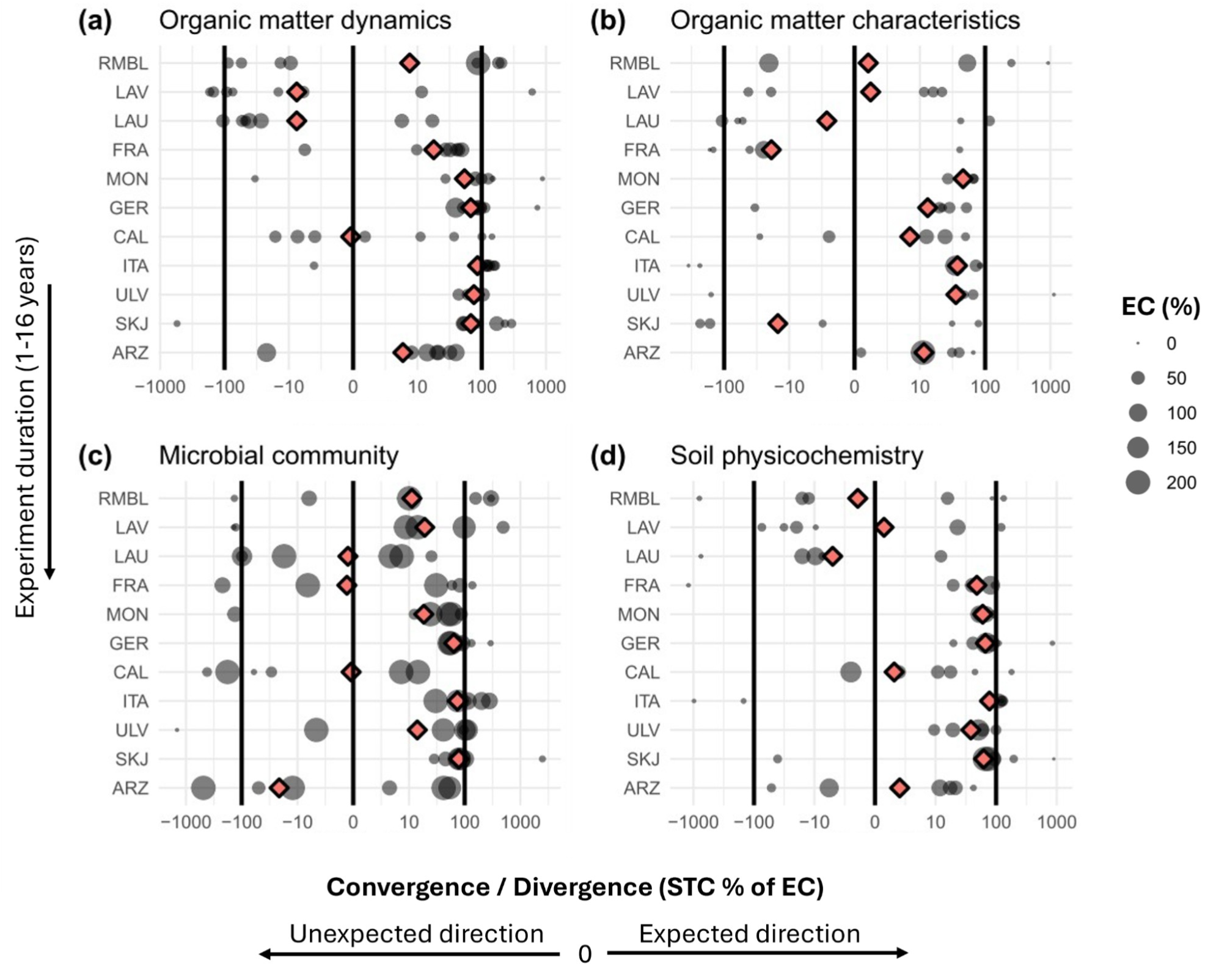
Topsoil responses to experimental climate change, expressed as short-term change (STC) relative to expected change (EC) for four functional dimensions of soil properties (panels a-d). Each experiment’s bootstrapped mean of each soil property is shown as round points (n = 5 to 8). Positive values indicate that STC follows the direction of EC (converging), while negative values indicate diverging STC. Diamonds indicate the geometric mean convergence across all soil properties of the respective functional dimension, weighted by EC (see Methods). The size of the points indicate expected change (back-transformed and relative to the mean of the respective high elevation sites). Abbreviations on the y-axis refer to the eleven experiments (see Table 1).

### 3.3. Regional variation in the pace of topsoil responses to climate change

No region-specific variables correlated significantly with convergence of either of the four soil functional dimensions across all eleven experiments (Spearman’s correlation analysis; Table S9). However, the highest Spearman’s rho values across the four dimensions ranged from 0.59 to 0.71 (Table S9), and our analysis lacked power to detect significant Spearman’s rho < 0.86 (power analysis: probability of type II errors (false negatives) = 0.2 (i.e., a statistical power of 0.8) and P = 0.05; Figure S5). We also directly tested whether convergence was a function of time. The results were not significant, but this was driven by Arizona, which was a large outlier in that it had a much longer experimental duration and much less convergence than expected compared to the other experiments (Figure 4). After excluding this experiment from the analysis, part of the variability in convergence of organic matter dynamics (P = 0.005, adj.R^2^ = 0.60, d.f. = 8) and soil physicochemistry (P = 0.035, adj.R^2^ = 0.38, d.f. = 8) could be linearly related to experiment duration (Figure 4). No significant relationship was observed for organic matter characteristics and the microbial community (Figure 4).

**Figure 4.**
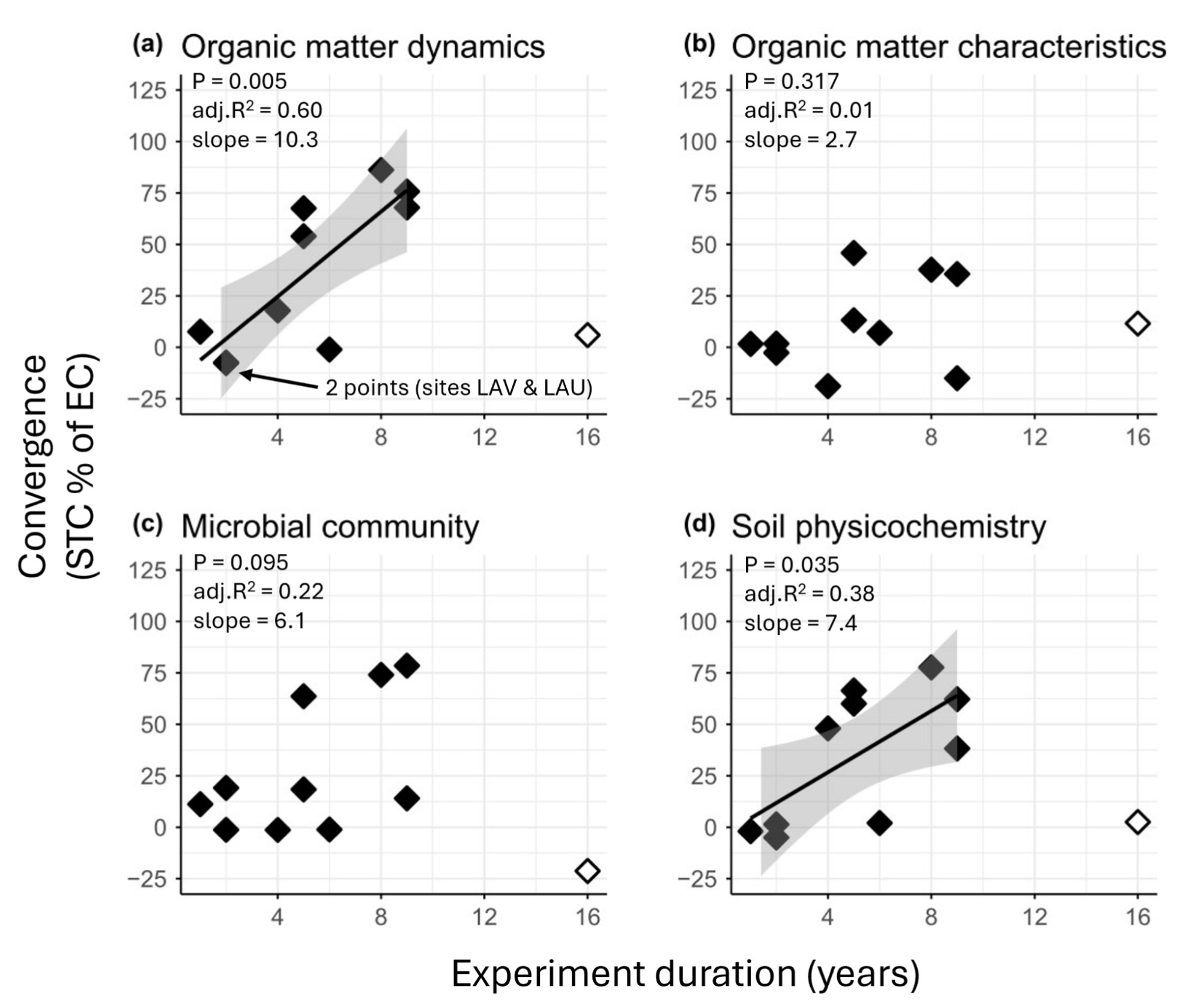
The extent of convergence between topsoil responses to experimental climate change (short-term change; STC) and expected change (EC), for the four functional dimensions of soil properties (panel a-d), as a function of experiment duration. The diamonds show the same values for convergence as presented in Figure 3. The open diamond denotes the outlier experiment Arizona, which was excluded from these linear regressions (fitted models with 95 % confidence intervals).

## 4 Discussion

### 4.1 High elevation topsoils can respond rapidly to climate change

While soil formation and the development of soil horizons may take centuries to millennia ^1,5^, we observed rapid responses of topsoil properties to experimental climate change. Across all experiments, which lasted between 1 to 16 years (on average 6 years), organic matter dynamics and soil physicochemistry had on average converged towards the expected long-term change by 33 and 32 %, respectively (Figure 3), with soils in some experiments converging up to 86 % in this time. Different soil properties tended to converge towards the expected long-term changes at a comparable pace (Figure 3; Figure S3), suggesting that – at least in young topsoils – the responses of soil properties are closely intertwined. For example, the rapid responses of soil physicochemistry in the topsoil could be caused by fast soil–climate responses such as changes in organic matter content affecting soil pH ^38,94^, or changes in aggregation and organic matter turnover affecting soil structure ^95,96^. Assuming that today’s lower elevation soils represent a reasonable expectation for the future state of high elevation soils, this could indicate that some aspects of soil functioning may keep pace with climate change without significant time lags. It is widely thought that slow soil-warming responses may limit the pace of vegetation responses ^97–99^, but the rapid response of most soil properties in this study challenges this view, at least for the type of subalpine and alpine ecosystems investigated here.

Although changes were rapid, it remains difficult to estimate how long convergence on the expected future state is likely to take. Based on a strongly simplified assumption of linear change, our results suggest that organic matter dynamics and soil physicochemistry could fully converge on the expected long-term state within approximately 15 years following experimental transplantation (linear extrapolation of relationships shown in Figure 4). This estimate should be interpreted with caution, especially given the large variability across regions and soil properties, but it may not be unrealistic. For example, a study along a geothermal gradient showed that topsoil organic carbon stocks in an Andosol equilibrated to 1.4-5.5 °C warming within 5-10 years ^100^. Furthermore, our experimental turfs were exposed to sudden climate change via transplantation, while in reality *in situ* soils will be exposed to more gradual climate change. Abrupt climate shifts are not unrealistic per se, because mountain climates fluctuate strongly between years, but transplantation imposes warmer and drier conditions more persistently. We estimate that the experiments simulated a cumulative warming effect equivalent to roughly 10 to >100 years of predicted climate change (Year_sim_ in Table 2, method section 2.7). Soil property responses might be even better able to track the more gradual climate change that will occur on this decadal timescales.

While most soil properties responded rapidly to experimental climate change, microbial communities and soil organic matter characteristics changed relatively slowly, albeit generally in the expected direction. Based on previous warming and drought experiments, we expected soil microbial community composition and functioning to shift rapidly and consistently over time ^101–105^, but found no significant linear effect of experiment duration and an overall convergence of only 23 % (ranging from -21 to 78 %, Figure 3). The slow and heterogeneous responsiveness of soil microbial communities might be explained by a number of factors. Firstly, soil microbial communities typically show a high degree of functional redundancy ^106–108^, which might allow high-elevation microbial communities to rapidly adjust microbially-mediated soil functioning to the new climate without major shifts in taxonomic composition. In support of this, we observed relatively modest colonization of the transplanted turfs by microbes from the low-elevation site. On average 17 % (range 6 - 35 %) of bacterial ASVs and 24 % (range 11 - 38 %) of fungal ASVs in the transplanted turfs were low-elevation colonizers (i.e. they were not observed in the high control site), and accounted for 7 % (1 - 20 %) and 18 % (4 - 38 %) of relative abundances, respectively. Together with proportionally higher local extinction rates of high-elevation ASVs in the transplanted turfs (Information S3, Figure S6), this suggests that soil functioning under warmer and drier climates was largely performed by a persistent set of high elevation taxa. A non-mutually exclusive explanation for the more muted microbial community responses could be that substantial components of the microbial community are determined indirectly by the plant community ^10,11,40,109,110^, which itself responds relatively slowly to climate change ^77^, rather than responding directly to altered climate.

Soil organic matter characteristics converged the least towards the expected long-term state (Figure 3, Figure S3), and their convergence was also not significantly linked to experiment duration (Figure 4). Notably, the fraction of unprotected carbon responded more rapidly than chemical characteristics of organic matter (Figure S3), probably because unprotected carbon can be vulnerable to rapid microbial decomposition ^34,111^, whereas soil organic matter chemistry integrates processes that operate over longer timescales ^68,70,112,113^. For the majority of experimental sites, this means that climate change induced carbon losses were more likely driven by declines in unprotected organic matter than in shifts of organic matter chemistry (Figure 2).

### 4.2 Soil-climate responses are system-specific and potentially non-linear, yet broadly predictable

As expected, the directionality of the elevational difference varied by soil properties and across the eleven investigated experiments (Figure 2), despite several consistent patterns in C and N contents, the degree of organic matter decomposition, soil pH, and potential microbial growth rates and carbon use efficiency (discussed in Information S4). The observations of both elevational increases and decreases in soil properties across regions implies that different mechanisms dominate the soil–climate response depending on climate, vegetation, or parent material. This highlights the risk of extrapolating system-specific mechanisms from case studies to diverse soil systems. While cross-site studies find fairly consistent responses to drought ^35,114,115^, such divergent patterns help explain the inconsistent responses to warming that are often observed ^32,33,36,116,117^.

We observed two types of responses that point to non-linearity in the response to soil properties to climate change: apparent overreactions and divergent reactions. Apparent overreactions generally occurred where elevation differences were small (Figure 3, Figures S3, S4). This suggests that overreactions were mostly the result of the large natural variation found in high elevation environments ^118^, because small differences between elevations mean that even relatively small short-term deviations can appear large when expressed relative to the expected long-term change. However, we also observed individual cases where the direction of short-term changes diverged from expected long-term change (negative values in Figure 3, Figure S3). This mostly occurred in experiments with shorter duration, suggesting that opposing responses could be an initial reaction to warming or drought. For example, warming can initially stimulate microbial activity and consumption of bioavailable organic matter, potentially producing transient changes in microbial biomass ^17,32,116,117,119^. The link to vegetation may be particularly important in this context. Warming-induced changes in vegetation can initially decrease SOC before later causing it to increase ^20^, or initially stimulate plant growth before slower shifts in physiology and functional composition reverse these trends ^77,120,121^. These and other differences in response rates could lead to temporal disequilibrium between soil and vegetation and contribute to nonlinear responses observed at short timescales ^12,24,122^. Nonetheless, gradual climate change in natural systems, as opposed to the sudden changes imposed by transplant experiments, might cause less disruption to soil and vegetation dynamics ^123^. To better understand the temporal dynamics of potential soil–plant disequilibria, monitoring soil–plant interactions over time will therefore be necessary^121,124–126^.

Despite the system-specificity and potential non-linearities, short-term change generally occurred in the direction of expected long-term soil–climate responses across all four functional dimensions (Figure 3). This implies that short-term responses may reflect processes similar to those that shape topsoil properties over long-term soil development. Alternatively, topsoil differences between high and low elevation sites (which developed in moderately different climates; Figure 2, Tables S4–S7) may be the result of different short-term dynamics rather than differences in the slower processes involved in soil development. For example, variable carbon contents across the investigated soils may result from the balance between productivity and decomposition, which is regulated by biotic climate-responses, rather than from differences in mineral stabilization potential, which is generated through chemical weathering. Importantly, these results help justify the use of space-for-time substitution along elevation gradients (with consistent parent material and topography) as a reasonable expectation for soil–climate responses, so long as these are not extrapolated beyond the regional contexts. Previous work ^127^ found that temporal dynamics of SOC stocks in China could be modelled based on spatial relationships between SOC and environmental variables. In contrast, a meta-analysis ^16^ found that responses of total soil C, N, and P to experimental climate change differed from patterns observed along climatic gradients, perhaps because experiments and gradients were not paired. We therefore propose that space-for-time substitutions along gradients of elevation, latitude, aridity, and geothermal activity may offer a valuable opportunity to forecast potential future soil conditions ^127–129^ and to validate numerical models ^130^, but only if sites are carefully selected to account for all relevant soil forming factors ^28^.

### 4.3 Linking soil responsiveness to climate and soil composition

The large majority of variation in convergence on the expected long term state remained unexplained, and we could not identify any drivers of soil responsiveness (i.e., the ability of a soil to change) for either of the four functional dimensions. Neither starting conditions nor experimental characteristics correlated significantly with the extent of convergence (Table S9). This could indicate that, across different systems, a strong time-dependence of convergence may outweigh effects of the magnitude of climate change on the rate of soil responses. However, despite including data from eleven regions, statistical power was too limited to detect all but the largest effect sizes (Figure S5).

Possible insights into factors driving differences in soil responsiveness may be provided by the Arizona experiment. Arizona was the warmest and driest experiment (17.8 °C MST, -533 mm water balance, Table 2), the only experiment classified as shrubland (Figure S2), and also displayed the least responsive soils over time (Figure 1, Figure 3). Arid conditions in this system might have slowed biological responses, since drought consistently slows biogeochemical cycles ^35,38,114,115^. Moreover, the soil in this experiment was less organic-rich than other regions, with a mineralogy more favorable to organic matter stabilization and with more microbially transformed and stable organic matter (Tables S4, S5 & S7), all of which might have limited microbial access to substrate. In contrast, the other investigated subalpine and alpine soils may be particularly responsive to climate change due to the accumulation of vulnerable organic matter (Information S1) ^37,131,132^. Under such conditions, alleviation of climatic constraints on biological processes could trigger rapid carbon losses ^24,34,111^. Observations of rapid soil-climate responses in other cool-climate ecosystems support this hypothesis. For example, microbial communities, decomposition dynamics, ecosystem respiration, and a range of other soil functions responded strongly to 2–8 years of climate manipulation across boreal, alpine, arctic, and subarctic ecosystems ^13,33,38,105^. We cannot conclude whether soils from arid regions, like those from the Arizona experiment, would take a longer time to converge towards the expected long-term state, or follow a trajectory towards a different state altogether. However, the contrast between the responsiveness of typical temperate and boreal ecosystems and dry, mineral-rich soils such as Arizona highlights the potential importance of soil composition and climate in determining soil responsiveness to climate change. It also indicates that our findings of rapid soil response to climate change should not be extrapolated beyond organic-rich and moist cool-climate ecosystems.

The potentially rapid and non-linear responses of soils to climate-change show that long-term monitoring of soil changes is important to understand how climate change impacts ecosystems. This may be particularly the case in vulnerable ecosystems like subalpine and alpine ecosystems where soil responses may even have the capacity to outpace vegetation responses ^77^. Time-resolved combined analysis of soil and vegetation responses to experimental climate-change could be a promising avenue to unravel the complex mechanisms and interactions with which ecosystems respond to change, and to better understand the implications that high soil responsiveness could have for ecosystem functioning. The large system-specificity we observed emphasizes that understanding and predicting soil responses to climate change requires observations across a diversity of environments, highlighting the value of long-term experiments across contrasting environmental conditions. Overall, our findings indicate that soils should not necessarily be considered slow components of the biosphere. While soils take centuries to millennia to develop, their topsoil properties and functions are far from inert; rather, they will change dynamically and rapidly (years to decades) in response to climate change.

## Data and Code availability statement

All data used for the statistical analysis in this study and the documented R code will be made available in a permanent open-access online repository upon publication of this study.

## Notes

### Competing Interest Statement

The authors have declared no competing interest.

