## Supplementary Material for "Rapid topsoil responses to experimental climate change"

### Information S1. Patterns across high elevation sites

Some features of the high elevation sites correlated with each other across the data set (Figure S7a), allowing a characterization of the main processes that shape the physicochemistry of these soils. We conducted four principal component analyses (PCAs), one for each functional dimension of soil properties (see first paragraph in Information S2). We then conducted a Pearson correlation analysis between the resulting principal components (PCs). The correlations between the principal components (PCs) can be interpreted based on their loadings (Table S10). In the following text, numbers in circles refer to the respective correlations in Figure S7a. Contents of C and N were higher in experiments with more organo-metallic complexes, metal oxides and extractable Ca ①, as well as in cooler and wetter settings ② (along continua of mean summer temperatures from 8.4 to 17.8°C and annual mean water balances from -533 to 2626 mm). This indicates that either mineral reactivity or microbial temperature and moisture limitation led to organic matter accumulation, both of which have been frequently observed for similar systems [111,133]. Organic matter was more undecomposed (based on chemical composition and thermal stability) in cooler and wetter settings ③, supporting the interpretation that low temperature limited organic matter decomposition. Unprotected organic matter (with larger C:N ratio) dominated over mineral-associated organic matter in soils with larger particle size, more alkaline pH and higher Ca contents (note that higher extractable Ca contents in this study were likely a function of higher cation exchange capacity with either higher organic matter contents or higher alkalinity) ④. This could either indicate organic matter protection in very stable microaggregates [134], or that unprotected organic matter dominated in systems where the mineral matrix was rather unreactive (and thus not able to protect OM). Notably, dominance of unprotected organic matter did not correlate with “undecomposed” chemical composition or low thermal stability of organic matter (Table S10b). The absence of such a relationship points toward the second hypothesis, namely that unprotected organic matter accumulates due to a lack of mineral reactivity. A second axis of variation in thermal stability that was detached from chemical composition (OM Characteristics PC3) was higher in experiments in which soils were more acidic and had higher contents of organo-metallic complexes but less clay ⑤. This could indicate that organo-metallic complexes were major agents of organic matter protection (and accumulation) in acidic soils, even though organic matter in such soils might have been chemically less decomposed.

In summary, cool (and wet) conditions in the investigated high elevation sites might limit organic matter decomposition and partially cause organic matter accumulation. In addition, chemical reactivity contributes to organic matter accumulation through mineral protection (for which the organic matter must not necessarily be fully decomposed [135,136]). However, where mineral reactivity is limited, unprotected organic matter (regardless of its degree of decomposition) dominates over protected organic matter across this data set. The identified high-elevation controls correspond well with a recent framework proposed for temperate grassland soils [68]. Lastly, soil bacterial communities at cooler and moister sites were dominated by the phyla Acidobacteriota, Chloroflexota and Verrucomicrobiota, whereas at warmer and drier sites by Bacteroidota and Proteobacteria ⑥.

### Information S2. Methods to investigate variation in convergence across experiments

To investigate whether region-specific variables could explain the extent of convergence across the eleven experiments, we first summarized the “starting conditions” (i.e. high elevation values) of the four functional dimensions (organic matter dynamics and characteristics, soil physicochemistry and microbial communities), as well as high elevation climate, experimentally simulated climate change, turf size, and experiment duration. Because many environmental factors co-vary, we first condensed them into principal components (PCs). For this, we conducted a principal component analysis (PCA, R-package “psych”, [87]) on the high elevation data across the eleven experiments for each functional dimension. We conducted an additional PCA to condense the variation in experiments related to design (plot size and experimental duration) and climate (climate at high elevation and experimental climate change). For microbial community variables we took a slightly different approach because non-metric multidimensional scaling (NMDS) was conducted for each experiment individually (see method section 2.4) and consequently comparison of microbial multidimensional scaling axes (MDSs) across all high sites would be meaningless. To constrain data complexity, we therefore aggregated the normalised count data of ASVs at the phylum level and filtered the most dominant phyla of bacteria and fungi to a cumulative relative read abundance of 90 % of the respective average communities to constrain data complexity (see [58]). This filtering resulted in the nine most dominant bacterial phyla and the three most dominant fungal phyla. We then used PCA to condense the relative abundances of these taxa together with CUE and specific growth to represent the microbial community “starting conditions” of the experiments. Subsequently, we performed Horn’s parallel analysis (R-package “paran”, default settings) for all PCA outputs and retained all principal components (PCs) with an adjusted Eigenvalue > 1. This yielded in total 12 PC axes describing soil starting conditions and experimental setting. In the following, we refer to them as the “predictor set”. One PC described organic matter dynamics (66 % of variation explained, $V_{exp}$), three PCs described organic matter characterization (88 % $V_{exp}$) four PCs described the microbial communities (69 % $V_{exp}$), three PCs described soil physicochemistry (91 % $V_{exp}$) and three PCs summarized the experimental setting (88 % $V_{exp}$). Loadings of the PCs are shown in Table S10, and remaining autocorrelation between the PCs is shown in Figure S7 and discussed in Information S4.

To explain the patterns of convergence across experiments, we then conducted Spearman's rank correlation. For this, convergence (i.e., short term change (STC) as % of expected change (EC)) of the four functional dimensions (organic matter dynamics, microbial community, soil physicochemistry and organic matter characterization) was correlated with all retained PCs from the predictor set. For rank correlation, ranks were assigned from the lowest to the highest value of convergence (STC % of EC). Rank correlation was chosen because the pooling of variables (during PCA for predictor variables and during calculation of geometric means for response variables) would render linear correlation coefficients difficult to interpret.

To account for repeated testing (14 explanatory PCs for each functional dimension), we applied the Benjamini-Hochberg correction for false discovery rates.

#### Information S3. Local microbial extinction and colonization in transplanted turfs

We conducted a supplementary analysis to estimate the extent of bacterial and fungal local extinction and colonization in the transplanted turfs. This analysis was conducted at the level of amplicon sequencing variants (ASVs), and for each of the eleven experiments individually. We considered an ASV to be “locally extinct” when it was recorded in the high elevation control (HH), but not in the transplanted turf (HL). We considered an ASV to be a “colonizer”, when it was recorded in the low elevation control (LL) and in the transplanted turf (HL), but not in the high elevation control (HH). Please note that these categories are indicative and approximate only, because we cannot truly know which ASVs were locally extinct and colonizing, versus which ASVs were simply not observed in the samples by chance or due to low abundance. The analysis was conducted in four steps. (1) We averaged community composition across all replicates for each experiment x treatment combination, and then counted the ASVs that fulfilled the above conditions. (2) To better contextualize this ASV turnover, we expressed the number of extinct ASVs as a percentage of the total number of ASVs in the respective HH treatment, and the number of colonizing ASVs as a percentage of the total number of ASVs in the respective HL treatment. (3) We further summed the relative abundance contributions of the extinct and colonizing ASVs, following the same definitions. For this, we converted ASV counts into relative abundance for each replicate, before averaging relative abundances for each experiment x treatment combination. (4) Lastly, we expressed the number and summed relative abundance of ASVs that colonized transplanted turfs as a percentage of the number and summed relative abundance of ASVs that were locally extinct in transplanted turfs. This was done to investigate if colonization through low elevation ASVs keeps pace with extinction of high elevation ASVs.

Detailed results are reported in Table S11 and Table S12. Briefly, on average 31.0 % percent of high elevation bacterial ASVs went locally extinct in the transplanted turfs (18.9 to 41.5 %). They accounted on average for 8.3 % of relative abundance in the high elevation controls (3.3 to 18.5 %). Colonization tended to lag slightly behind (Figure S6), because on average 17.0 % of bacterial ASVs in the transplanted turfs were colonizers (5.6 % to 35.4 %). The fraction of relative abundance that the colonizers occupied was more comparable to the fraction that the extinct ASVs had occupied (Figure S6), on average 6.5 % (1.2 % to 19.5 %). Numbers of locally extinct and colonizing ASVs tended to be slightly higher for fungi than for bacteria. On average 36.9 % of high elevation-specialized fungal ASVs went locally extinct in transplanted turfs (30.0 % to 46.0 %), and on average 23.5 % of fungal ASVs in the transplanted turf were colonizers (10.9 % to 37.7 %). The locally extinct and colonizing ASVs were relatively more dominant in fungal than in bacterial communities: On average, locally extinct fungal ASVs contributed 26.0 % of relative abundance (9.4 % to 48.0 %), and colonizing fungal ASVs contributed on average 18.4 % (3.7 % to 37.9 %).

#### Information S4. Dominant patterns of elevational differences

Based on a space-for-time approach, we assumed that elevational differences represent the expected change that soils will undergo in response to climate change in the long term. We compared pairwise differences between soils which formed in warmer drier climates (low elevation) and their counterparts which formed in cooler wetter climates (high elevation). Several patterns were dominant across experiments. Soils which developed at low elevation tended to accumulate less C and N than their high elevation counterparts (Figure 2a). Organic matter was generally more decomposed in low elevation soils. Low elevation soils also tended to contain a larger proportion of strongly mineral-associated SOM, although this pattern was less distinct (Figure 2b). These observations are consistent with the accumulation of poorly decomposed particulate organic matter in cold biomes [111], and with greater vulnerability of such unprotected organic matter in response to warming [34]. Despite these dominant patterns of organic matter dynamics and characteristics, we also observed contrasting elevational differences across the eleven experiments. This implies that different mechanisms dominate the soil-climate response in different soil systems [124]. For example, in Grainau (Germany) which showed the dominant pattern, low elevation soils had lower soil organic matter contents and a smaller fraction of unprotected C, and organic matter was more decomposed as compared to high elevation soils. It is likely that decomposition matched organic matter input more closely in the warmer and drier low elevation soils than in the cooler and moister high elevation soils [24,34,132,137]. In contrast in Calanda (Switzerland), warmer (and drier) low elevation soils accumulated unprotected and less decomposed OM and had higher soil organic matter contents, possibly due to drought-induced deceleration of organic matter turnover [38,138].

Low elevation soils consistently hosted less microbial biomass and consequently showed lower rates of absolute microbial growth and respiration than their high elevation counterparts. Potential specific growth of microbial communities was slower in low elevation soils as compared to corresponding cooler and moister high elevation soils. A similar community-wide reduction of growth rates was recently also described in response to transplantation-induced warming *in situ* [39], and in response to experimental drought [139]. In addition to slowed growth, low elevation microbial communities used carbon less efficiently, as also observed in a tropical system [41]. Lower carbon use efficiency and slower microbial turnover in warmer drier systems could be a consequence of altered substrate composition (but this was not measured) after depletion of readily available substrate. Such a response could either be directly caused through increased metabolic cost [140–142], or indirectly through shifts in (active) microbial community composition [56–58]. Alternatively, drier conditions at lower elevation sites could reduce the number of actively growing taxa, as well as reduce their growth rates [139]. Microbial communities also shifted with elevation. General trends at the phylum level are shown in Table S3. However, it is difficult to identify meaningful patterns because microbial community composition varied strongly across experiments. More in-depth analysis of this dataset focused on alterations of functional potential would be an interesting and promising next step.

Many experiments were conducted on limestone, and relatively high pH values indicate that weathering was not very advanced (Table 1). The high elevation soils had consistently lower pH than their low elevation counterparts, possibly due to acidification through higher organic matter contents, or due to more leaching at high elevation [143]. Altogether, climate seemed to shape elevational differences across this dataset (Figure 2) mainly through biological processes rather than through weathering. This conclusion is consistent with the fact that montane soils in mid- to high-latitudes are often in an early stage of pedogenesis due to their young age and climatically slowed weathering processes [131,144–146].

### References (Supplementary Information)

### Supplementary Figures

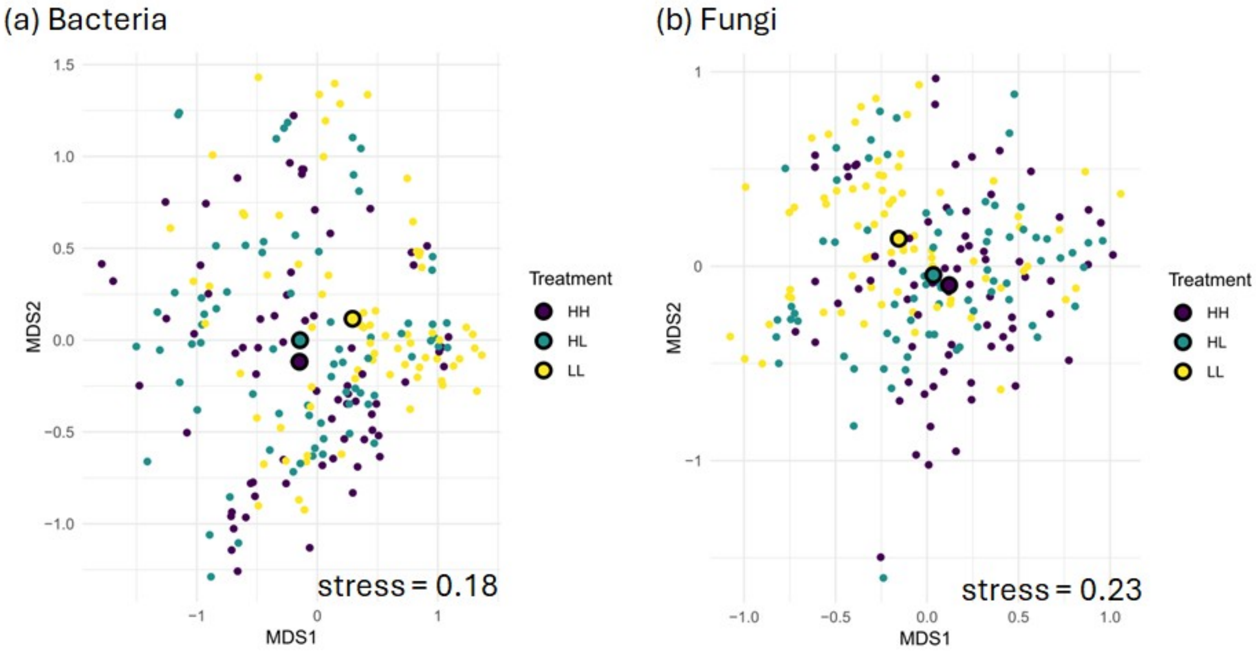


**Figure S1.** NMDS of bacterial (a) and fungal (b) communities across all samples (n = 216). Large circles show average values across treatment. Abbreviations: HH = high soil at high elevation; LL = low soil at low elevation; HL = high soil at low elevation (i.e. transplanted soil).

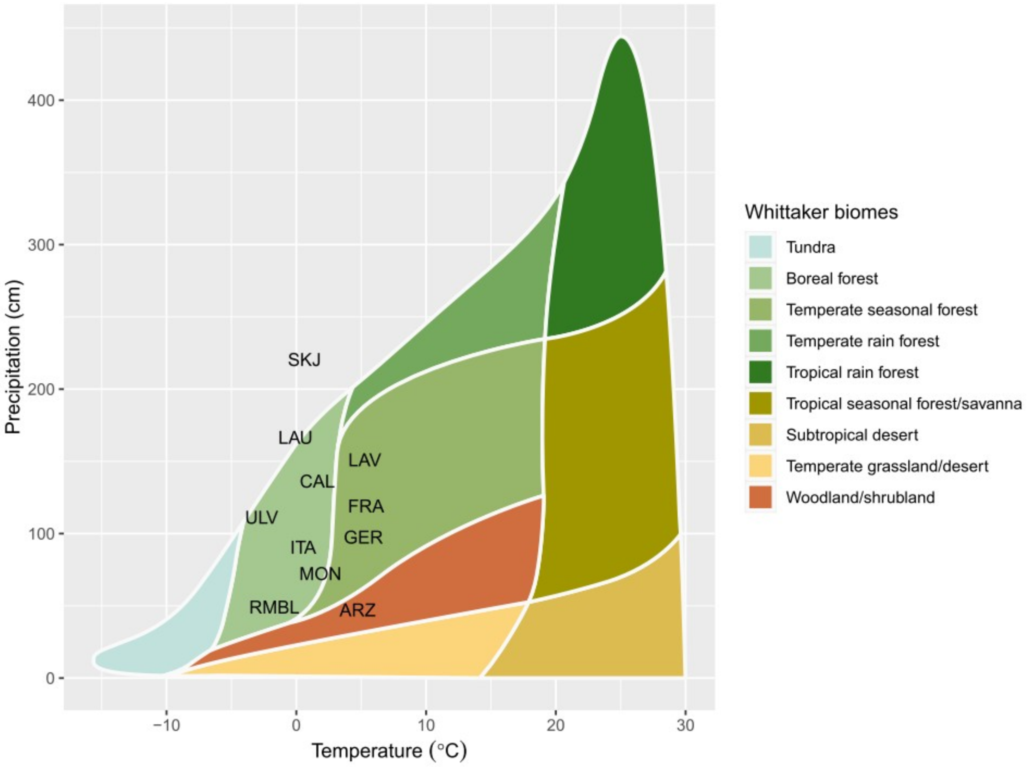


**Figure S2.** The eleven experimental sites (high elevation) plotted onto Whittaker´s Biome Diagram to visualize the degree of climatic consistency among the experiments. Plotted are mean annual temperature and mean annual precipitation. Experiment name abbreviations are listed in Table 1.

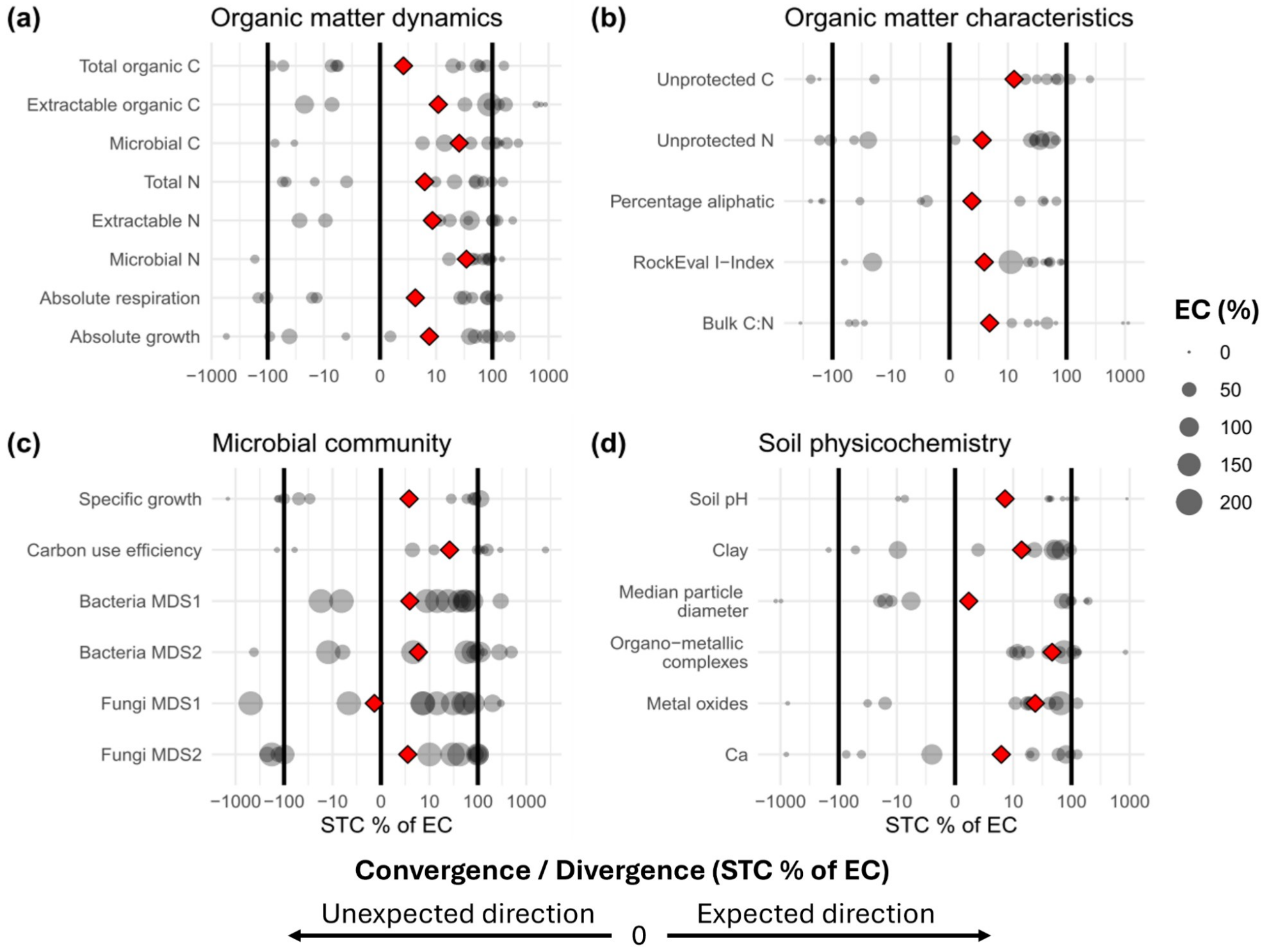


**Figure S3.** Convergence of all measured soil properties, expressed as short-term change (STC) relative to expected change (EC; i.e. the difference between low and high elevation sites). For each soil property, the central tendency (i.e. geometric mean) of each experiment is shown (n = 11). Negative values indicate that STC moved against the expected direction. Size of the points shows the back-transformed expected change (EC), expressed relative to the mean of the respective high elevation sites.

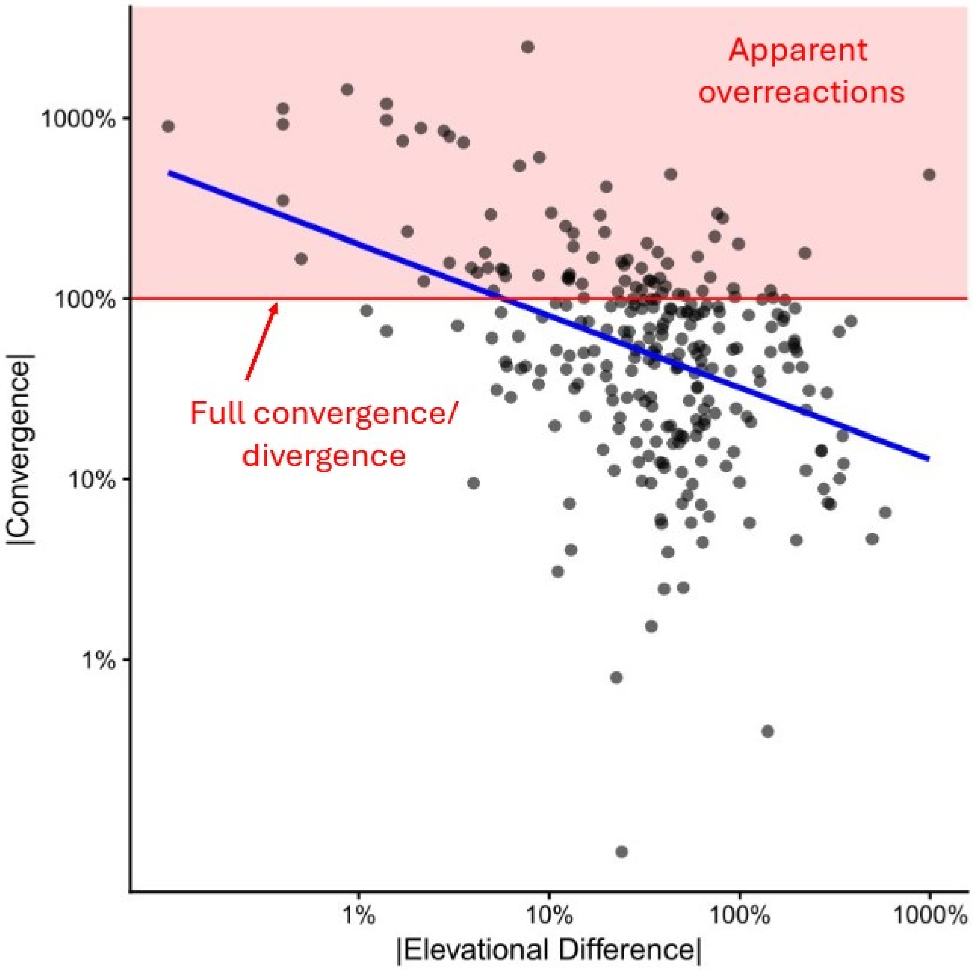


**Figure S4.** We tested if and how convergence was related to the size of elevational differences. The magnitude (i.e., absolute value, without sign) of convergence/divergence across all soil properties and regions decreased within increasing elevational differences of the soil properties (ED, absolute values without sign, percentage indicates value of low elevation controls relative to value of high elevation controls, see method section 2.8). The relationship is best described by a power function ($P < 0.001$, adj. $R^2 = 0.16$, coefficient = -0.40, d.f. = 262.3, Table S13). Shown are the ED - convergence pairs for all datapoints (i.e. 25 variables x 11 experiments = 275 datapoints), and the fixed-effect power-function relationship (blue line). The red area indicates apparent overreactions (i.e. absolute value of convergence > 100 %).

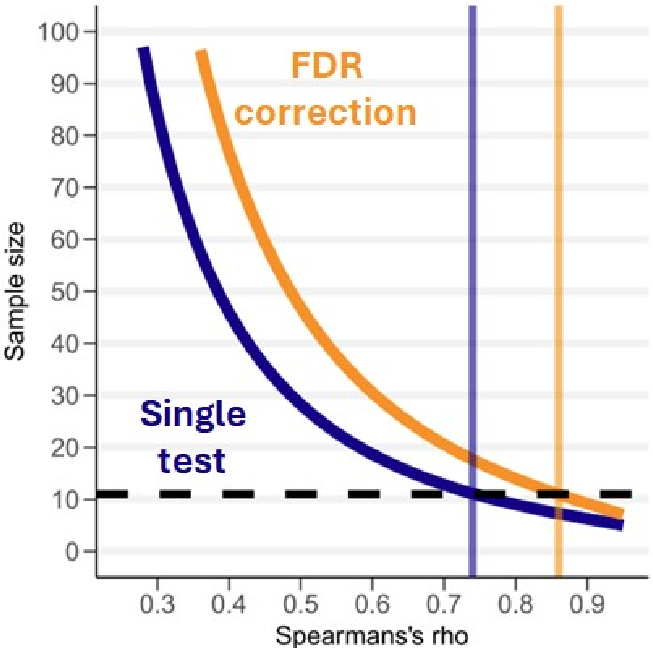


**Figure S5.** Results from a power analysis. Solid curves show the sample size that is required to discover a correlation with a certain Spearman’s rho with a power of 0.8, at a threshold of $P < 0.05$. Dark blue indicates the relationship for a single test, light orange indicates the relationship after the FDR correction on the present data set. Vertical lines indicate the lowest Spearman’s rho that can be detected with $n = 11$ (rho = 0.74 for a single test, and 0.86 for multiple tests). Relationships between experimental response and an explanatory variable need to be very strong to be reliably (i.e. at a power = 0.8) detected.

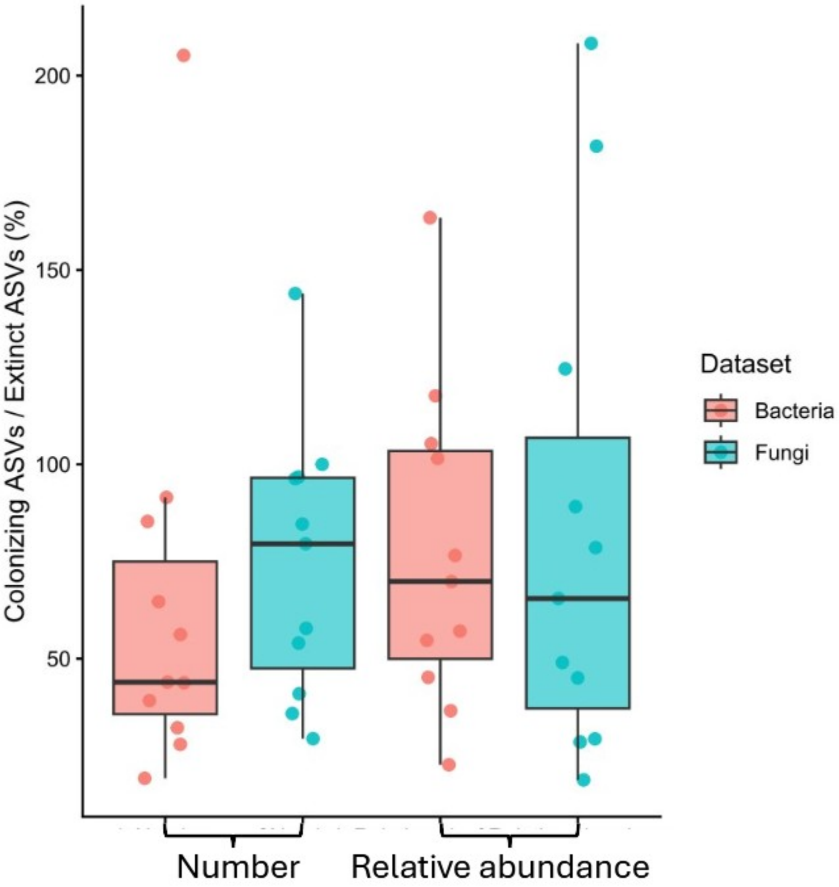


**Figure S6.** The number and summed relative abundance of amplicon sequencing variants (ASVs) that colonize transplanted turfs expressed as a percentage of the number and summed relative abundance of ASVs that go extinct in transplanted turfs. This figure shows that, in general, colonization through low-elevation taxa is on the same order of magnitude but does not entirely keep pace with local extinction of high-elevation taxa. Boxplots show the median and 25th and 75th quantile. Points show values for each of the eleven experiments. For definitions of “locally extinct” and “colonizing”, and the methods of calculation, please see Information S3.

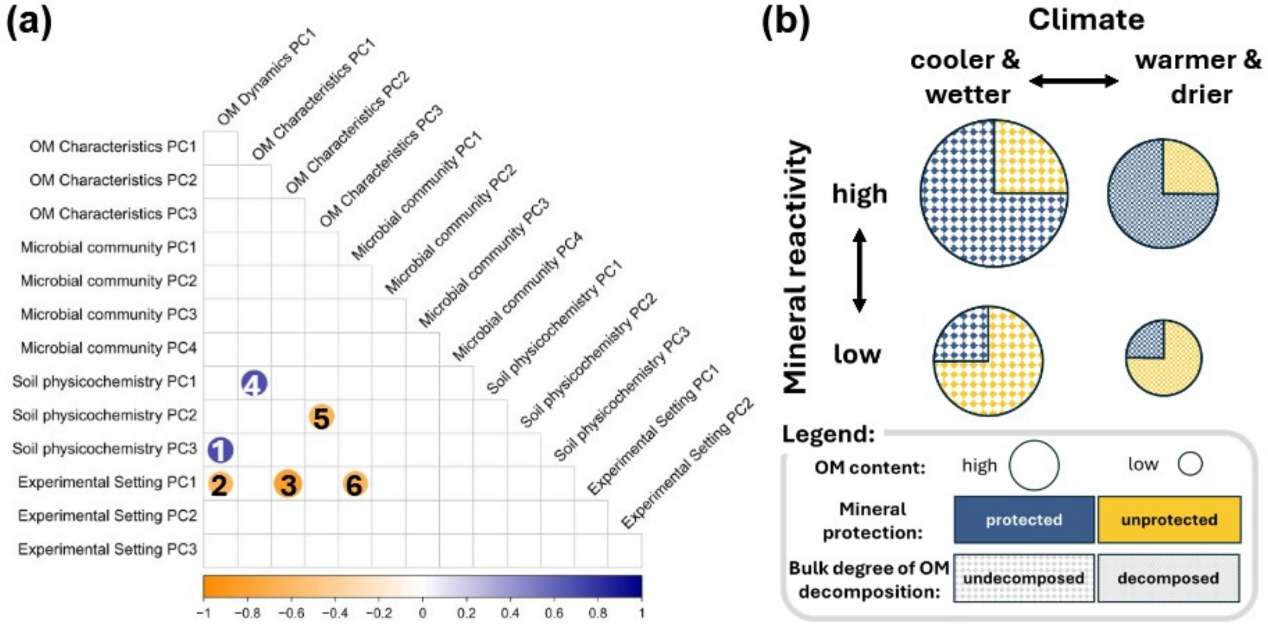



**Figure S7.** Panel (a) Matrix showing significant correlations between the principal components (PCs) of the four functional dimensions of soil properties of the high elevation sites (Pearson’s, $P < 0.05$). Four PCAs were performed on the four functional dimensions, and the PCs of these four PCAs were then correlated. For loadings of the PCs, see Table S10. Circle size and color indicate the strength of the relationships (Pearson correlation coefficient), and numbers aid in the text Information S1. Panel (b) Conceptual summary of the dynamics that shape the high elevation sites, based on panel (a) and Table S10. For a detailed explanation, see Information S1. Abbreviations: OM = Organic matter.

### Supplementary Tables

**Table S1**. Results of the three main Principal Components (adjusted Eigenvalues > 1) of the PCA shown in Figure 1b. The top shows adjusted Eigenvalues (calculated with Horn’s parallel analysis, R-package “paran”, default settings) and individual as well as cumulative variability explained by the PCs. Loadings are shown for all input variables.

| | PC1 | PC2 | PC3 |
|---|---|---|---|
| **Adj. Eigenvalue** | 4.68 | 1.81 | 1.26 |
| **Proportion of variability** | 28.6 | 18.0 | 14.3 |
| **Cumulative variability** | 28.6 | 46.5 | 60.8 |
| Total organic C | 0.87 | 0.37 | 0.25 |
| Total N | 0.85 | 0.16 | 0.41 |
| Extractable organic C | 0.69 | -0.41 | 0.08 |
| Extractable N | 0.45 | -0.19 | -0.04 |
| Microbial C | 0.91 | -0.07 | 0.31 |
| Microbial N | 0.86 | -0.25 | 0.06 |
| Absolute respiration | 0.8 | 0.36 | 0.01 |
| Absolute growth | 0.81 | -0.04 | 0.22 |
| Unprotected C | 0.19 | 0.61 | 0.09 |
| Unprotected N | 0.2 | 0.93 | 0.05 |
| RockEval I-Index | 0.72 | -0.16 | -0.58 |
| Bulk C:N | -0.06 | 0.58 | -0.5 |
| Percentage aliphatic | 0.59 | 0.06 | 0.2 |
| Ascomycota | -0.49 | 0.08 | 0.49 |
| Basidiomycota | 0.37 | -0.1 | -0.59 |
| Mortierellomycota | -0.05 | -0.07 | 0.45 |
| Acidobacteriota | -0.14 | -0.1 | -0.86 |
| Actinobacteriota | 0 | -0.57 | 0.37 |
| Bacteroidota | -0.33 | 0.31 | 0.49 |
| Chloroflexi | 0.25 | -0.44 | -0.21 |
| Firmicutes | 0.6 | -0.27 | 0.23 |
| Myxococcota | 0.16 | 0.73 | 0.23 |
| Planctomycetota | 0.62 | 0.31 | -0.45 |
| Proteobacteria | -0.11 | 0.74 | -0.13 |
| Verrucomicrobiota | 0.31 | -0.64 | 0 |
| Carbon use efficiency | 0.39 | -0.6 | 0.44 |
| Specific growth | -0.02 | 0.02 | -0.09 |
| Soil pH | 0.06 | 0.81 | 0.17 |
| Clay | -0.77 | -0.12 | 0.45 |
| Median particle diameter | 0.57 | 0.51 | -0.28 |
| Organo-metallic complexes | 0.45 | -0.62 | 0.32 |
| Metal oxides | -0.23 | -0.13 | 0.72 |
| Ca | 0.55 | 0.61 | 0.35 |
| Plot size | 0.49 | -0.29 | 0.02 |
| MWB (high site) | 0.4 | -0.08 | -0.68 |
| MST (high site) | -0.69 | 0.31 | 0.43 |
| delta MST | -0.75 | -0.14 | -0.32 |
| delta MWB | -0.61 | -0.26 | -0.41 |

**Table S2.** Standard deviations (SDs) relative to means for analytical triplicates, expressed as percent. Shown are minimum, mean and maximum values across the nine triplicates (high soil at high elevation; low soil at low elevation; transplanted soil; for the experiments Arizona, Calanda and Montana) for each variable.

| | SD rel. to mean (%) | | |
|---|---|---|---|
| | min. | mean | max. |
| **Organic matter characteristics** | | | |
| Unprotected C | 1 | 9 | 24 |
| Unprotected N | 1 | 7 | 19 |
| Percentage aliphatic | 2 | 7 | 13 |
| Thermal stability | 2 | 6 | 15 |
| Bulk C:N | 1 | 8 | 17 |
| **Soil physicochemistry** | | | |
| Soil pH | 1 | 2 | 4 |
| Clay | 2 | 5 | 8 |
| Median particle diameter | 3 | 7 | 13 |
| Organo-metallic complexes | 1 | 3 | 6 |
| Metal oxides | 1 | 3 | 7 |
| Ca | 1 | 9 | 26 |

**Table S3.** Phyla of bacteria (a) and fungi (b) of which relative abundances (based on normalised counts) correlate with multidimensional scaling axes (MDS) across all samples (see Figure S1). Shown are Spearman’s rho values that remain significant after false discovery correction ($q < 0.05$). Rho values larger than ± 0.50 are highlighted.

**(a) Bacteria**

| Phylum | MDS1 | MDS2 |
|---|---|---|
| Unassigned | 0.57 | |
| Abditibacteriota | -0.31 | 0.53 |
| Acidobacteriota | | -0.41 |
| Actinobacteriota | | -0.29 |
| Armatimonadota | -0.40 | 0.28 |
| Bacteroidota | -0.15 | 0.52 |
| Bdellovibrionota | | 0.52 |
| Campilobacterota | | |
| Chloroflexi | | -0.37 |
| Crenarchaeota | 0.42 | 0.62 |
| Cyanobacteria | 0.39 | 0.39 |
| Deinococcota | -0.17 | 0.18 |
| Dependentiae | | -0.27 |
| Desulfobacterota | 0.38 | |
| Elusimicrobiota | | 0.27 |
| Entotheonellaeota | 0.70 | 0.34 |
| Euryarchaeota | 0.26 | 0.17 |
| FCPU426 | | -0.19 |
| Fibrobacterota | 0.26 | |
| Firmicutes | | |
| GAL15 | | |
| Gemmatimonadota | | 0.36 |
| Halobacterota | | |

**(a) Bacteria (continued)**

| | | |
|---|---|---|
| Hydrogenedentes | | |
| Latescibacterota | 0.73 | |
| MBNT15 | | |
| Methylomirabilota | 0.70 | |
| Micrarchaeota | 0.28 | |
| Myxococcota | 0.63 | 0.30 |
| NB1-j | 0.66 | |
| Nanoarchaeota | 0.40 | 0.40 |
| Nitrospirota | 0.59 | 0.46 |
| Patescibacteria | 0.34 | |
| Planctomycetota | 0.56 | -0.36 |
| Proteobacteria | -0.22 | 0.25 |
| RCP2-54 | -0.77 | -0.23 |
| SAR324 clade(Marine group B) | 0.29 | 0.22 |
| Spirochaetota | 0.35 | |
| Sumerlaeota | 0.18 | 0.17 |
| Sva0485 | | |
| Thermoplasmatota | | 0.43 |
| Verrucomicrobiota | | -0.35 |
| WPS-2 | -0.68 | -0.27 |
| WS2 | | |
| WS4 | 0.20 | |
| Zixibacteria | | |

**(b) Fungi**

| Phylum | MDS1 | MDS2 |
|---|---|---|
| Unassigned | -0.26 | 0.48 |
| Aphelidiomycota | | |
| Ascomycota | -0.20 | |
| Basidiobolomycota | | |
| Basidiomycota | 0.31 | -0.17 |
| Blastocladiomycota | -0.26 | 0.37 |
| Calcarisporiellomycota | | -0.16 |
| Chytridiomycota | -0.49 | 0.21 |
| Entomophthoromycota | | |
| Entorrhizomycota | | -0.19 |
| Glomeromycota | -0.45 | 0.43 |
| Kickxellomycota | -0.28 | 0.21 |
| Monoblepharomycota | | |
| Mortierellomycota | -0.36 | 0.29 |
| Mucoromycota | 0.47 | -0.29 |
| Olpidiomycota | -0.48 | 0.20 |
| Rozellomycota | | 0.22 |
| Zoopagomycota | -0.16 | |

**Table S4.** Mean values and standard deviation (s.d.) for variables that describe organic matter dynamics. The number of experimental replicates is indicated in column “n”. Abbreviations: HH = high soil at high elevation; LL = low soil at low elevation; HL = high soil at low elevation (i.e. transplanted soil). Site abbreviations are listed in Table 1.

| Site | n | Treat. | TOC | | TN | | extrOC | | extrN | | Cmic | | Nmic | | absR | | absG | |
|---|---|---|---|---|---|---|---|---|---|---|---|---|---|---|---|---|---|---|
| | | | g C $kg^{-1}$ | | g N $kg^{-1}$ | | µg C $g^{-1}$ | | µg N $g^{-1}$ | | µg C $g^{-1}$ | | µg N $g^{-1}$ | | µg C $g^{-1}$ $h^{-1}$ | | µg C $g^{-1}$ $h^{-1}$ | |
| | | | mean | s.d. | mean | s.d. | mean | s.d. | mean | s.d. | mean | s.d. | mean | s.d. | mean | s.d. | mean | s.d. |
| ARZ | 7 | HH | 45.89 | 1.66 | 4.09 | 0.13 | 88.88 | 23.06 | 36.39 | 8.77 | 1029.52 | 691.56 | 54.64 | 38.06 | 0.95 | 0.18 | 0.33 | 0.25 |
| ARZ | 7 | HL | 39.86 | 3.38 | 3.52 | 0.27 | 68.07 | 9.10 | 35.03 | 16.65 | 892.22 | 339.82 | 64.94 | 23.76 | 0.77 | 0.35 | 0.21 | 0.05 |
| ARZ | 7 | LL | 15.99 | 2.89 | 1.41 | 0.25 | 182.99 | 13.91 | 16.90 | 3.30 | 66.75 | 7.55 | 14.30 | 8.65 | 0.38 | 0.16 | 0.03 | 0.01 |
| CAL | 8 | HH | 109.26 | 10.16 | 9.34 | 0.85 | 258.50 | 85.58 | 54.30 | 10.39 | 4434.30 | 558.99 | 650.26 | 75.07 | 5.03 | 0.50 | 1.57 | 0.23 |
| CAL | 8 | HL | 105.47 | 5.78 | 9.19 | 0.54 | 264.24 | 65.50 | 58.02 | 7.80 | 4020.75 | 547.00 | 548.78 | 81.18 | 5.33 | 1.34 | 1.58 | 0.47 |
| CAL | 8 | LL | 163.50 | 7.27 | 13.22 | 1.48 | 309.62 | 61.11 | 64.62 | 3.51 | 4152.61 | 558.36 | 550.19 | 117.40 | 3.19 | 0.65 | 1.04 | 0.24 |
| FRA | 8 | HH | 87.30 | 8.21 | 8.17 | 0.45 | 362.93 | 156.88 | 77.61 | 26.52 | 3084.65 | 805.12 | 519.21 | 128.28 | 5.09 | 1.09 | 2.63 | 0.78 |
| FRA | 8 | HL | 89.31 | 10.89 | 7.93 | 0.52 | 292.29 | 52.33 | 71.30 | 13.60 | 2482.12 | 488.56 | 412.92 | 89.68 | 4.33 | 0.39 | 1.86 | 0.41 |
| FRA | 8 | LL | 53.27 | 5.25 | 5.67 | 0.43 | 140.30 | 13.81 | 38.69 | 4.28 | 1627.56 | 135.87 | 272.35 | 24.03 | 2.30 | 0.43 | 1.05 | 0.19 |
| GER | 8 | HH | 186.49 | 28.48 | 15.65 | 2.08 | 358.57 | 48.44 | 21.71 | 6.14 | 4173.57 | 562.83 | 437.02 | 33.98 | 7.23 | 1.13 | 2.24 | 0.55 |
| GER | 8 | HL | 124.53 | 11.51 | 10.84 | 0.79 | 251.54 | 105.43 | 32.76 | 22.38 | 2733.93 | 1140.33 | 508.06 | 392.14 | 3.27 | 0.85 | 0.85 | 0.47 |
| GER | 8 | LL | 107.89 | 9.32 | 10.71 | 0.69 | 344.07 | 57.94 | 48.41 | 12.37 | 2889.81 | 575.80 | 586.51 | 109.05 | 2.53 | 0.45 | 0.73 | 0.21 |
| ITA | 3 | HH | 66.35 | 11.24 | 7.04 | 0.99 | 172.37 | 33.75 | 43.56 | 6.34 | 1906.35 | 543.17 | 218.30 | 16.29 | 0.97 | 0.36 | 0.27 | 0.10 |
| ITA | 3 | HL | 39.19 | 0.97 | 4.24 | 0.15 | 85.88 | 17.23 | 24.26 | 11.22 | 957.48 | 17.63 | 135.05 | 33.80 | 0.72 | 0.09 | 0.27 | 0.05 |
| ITA | 3 | LL | 49.66 | 15.35 | 5.24 | 1.48 | 105.21 | 28.39 | 27.70 | 4.81 | 1095.75 | 264.46 | 123.37 | 31.99 | 0.79 | 0.11 | 0.29 | 0.08 |
| LAU | 8 | HH | 95.45 | 27.69 | 7.55 | 2.03 | 495.81 | 110.59 | 105.49 | 50.01 | 3158.00 | 1012.61 | 494.84 | 152.40 | 2.57 | 0.79 | 1.35 | 0.50 |
| LAU | 8 | HL | 114.31 | 19.66 | 8.59 | 1.24 | 516.06 | 70.56 | 126.02 | 19.82 | 3047.39 | 691.54 | 452.21 | 93.49 | 3.91 | 1.34 | 1.76 | 0.62 |
| LAU | 8 | LL | 59.79 | 9.35 | 5.33 | 0.69 | 182.65 | 20.05 | 32.07 | 3.61 | 1377.61 | 476.05 | 238.66 | 83.26 | 1.33 | 0.52 | 0.37 | 0.14 |
| LAV | 8 | HH | 144.56 | 31.92 | 9.30 | 1.46 | 212.53 | 42.72 | 102.18 | 66.26 | 3710.39 | 564.10 | 460.94 | 91.70 | 5.09 | 1.19 | 2.29 | 0.79 |
| LAV | 8 | HL | 148.26 | 16.38 | 9.59 | 0.80 | 302.86 | 64.71 | 97.60 | 33.26 | 4170.73 | 668.15 | 599.47 | 131.01 | 7.40 | 2.17 | 2.90 | 0.83 |
| LAV | 8 | LL | 88.65 | 23.92 | 7.50 | 1.61 | 227.36 | 120.55 | 57.00 | 35.65 | 3099.70 | 498.97 | 378.06 | 100.13 | 3.53 | 0.59 | 1.61 | 0.41 |
| MON | 8 | HH | 83.96 | 20.41 | 3.93 | 0.51 | 123.84 | 28.20 | 44.87 | 15.22 | 1063.33 | 135.96 | 174.01 | 58.41 | 3.81 | 2.37 | 0.63 | 0.23 |
| MON | 8 | HL | 78.24 | 15.31 | 4.62 | 0.58 | 84.77 | 16.61 | 28.00 | 10.23 | 1034.80 | 212.59 | 156.26 | 31.62 | 1.97 | 0.62 | 0.35 | 0.14 |
| MON | 8 | LL | 64.96 | 14.83 | 5.34 | 0.92 | 119.44 | 64.93 | 27.91 | 17.36 | 1141.52 | 396.15 | 162.58 | 42.83 | 1.50 | 0.68 | 0.41 | 0.33 |
| RMBL | 5 | HH | 42.00 | 21.38 | 3.51 | 1.46 | 73.38 | 30.10 | 22.29 | 9.31 | 604.55 | 215.87 | 51.13 | 17.02 | 1.73 | 0.77 | 0.51 | 0.12 |
| RMBL | 5 | HL | 34.03 | 3.49 | 3.05 | 0.37 | 191.42 | 24.82 | 21.20 | 5.85 | 171.79 | 103.00 | 39.08 | 4.98 | 1.65 | 0.59 | 0.15 | 0.10 |
| RMBL | 4 | LL | 50.88 | 7.47 | 4.38 | 0.57 | 206.85 | 18.99 | 33.37 | 6.77 | 365.98 | 159.10 | 36.49 | 18.10 | 2.16 | 0.49 | 0.33 | 0.13 |
| SKJ | 4 | HH | 45.85 | 11.02 | 3.53 | 0.71 | 171.00 | 17.97 | 36.87 | 5.90 | 975.73 | 109.62 | 220.01 | 15.81 | 2.85 | 1.20 | 0.44 | 0.03 |
| SKJ | 5 | HL | 59.11 | 2.84 | 4.67 | 0.36 | 346.65 | 56.15 | 46.86 | 12.03 | 1476.87 | 374.32 | 279.05 | 41.34 | 2.25 | 0.26 | 0.64 | 0.14 |
| SKJ | 5 | LL | 70.48 | 11.54 | 5.74 | 0.47 | 272.91 | 97.97 | 41.27 | 5.39 | 1142.40 | 560.28 | 306.05 | 30.10 | 2.15 | 0.38 | 0.41 | 0.27 |
| ULV | 5 | HH | 131.46 | 31.28 | 10.06 | 1.95 | 388.78 | 111.47 | 154.91 | 84.68 | 3465.52 | 1332.01 | 558.06 | 154.14 | 5.62 | 1.42 | 1.88 | 0.99 |
| ULV | 5 | HL | 104.13 | 17.73 | 7.65 | 1.09 | 255.07 | 70.31 | 67.55 | 31.46 | 1793.83 | 784.82 | 318.46 | 136.56 | 4.75 | 2.12 | 1.11 | 0.71 |
| ULV | 5 | LL | 86.03 | 22.93 | 6.58 | 1.73 | 243.96 | 60.58 | 71.05 | 60.41 | 1550.73 | 557.70 | 277.62 | 61.91 | 3.58 | 0.82 | 0.79 | 0.26 |

**Table S5.** Mean values for variables that describe organic matter characteristics. For standard deviations of analytical replicates of the measurements, please see Table S2. Abbreviations: HH = high soil at high elevation; LL = low soil at low elevation; HL = high soil at low elevation (i.e. transplanted soil). Site abbreviations are listed in Table 1.

| Site | Treat. | $C_{unprot.}$ | $N_{unprot.}$ | I-Index | bulk C:N | %aliphatic |
| --- | --- | --- | --- | --- | --- | --- |
| | | % | % | - | - | % |
| ARZ | HH | 42.4 | 56.1 | 0.03 | 13.1 | 65.3 |
| ARZ | HL | 39.6 | 56.0 | 0.04 | 13.2 | 58.3 |
| ARZ | LL | 33.4 | 68.7 | 0.11 | 13.3 | 47.7 |
| CAL | HH | 45.4 | 39.1 | 0.42 | 13.6 | 67.6 |
| CAL | HL | 49.0 | 45.3 | 0.39 | 13.4 | 67.0 |
| CAL | LL | 73.9 | 64.5 | 0.36 | 14.5 | 94.8 |
| FRA | HH | 54.9 | 23.4 | 0.41 | 12.5 | 66.5 |
| FRA | HL | 54.4 | 28.9 | 0.40 | 13.1 | 71.9 |
| FRA | LL | 55.2 | 1.0 | 0.38 | 10.9 | 62.8 |
| GER | HH | 72.8 | 67.9 | 0.31 | 13.9 | 77.8 |
| GER | HL | 68.1 | 61.3 | 0.27 | 13.4 | 81.5 |
| GER | LL | 49.1 | 44.7 | 0.23 | 11.7 | 66.7 |
| ITA | HH | 50.0 | 16.6 | 0.39 | 11.0 | 75.5 |
| ITA | HL | 64.3 | 24.0 | 0.37 | 10.8 | 72.3 |
| ITA | LL | 69.8 | 37.8 | 0.37 | 11.0 | 76.8 |
| LAU | HH | 39.3 | 19.7 | 0.34 | 14.7 | 70.6 |
| LAU | HL | 52.3 | 28.0 | 0.36 | 15.5 | 68.3 |
| LAU | LL | 50.5 | 12.0 | 0.32 | 13.1 | 65.3 |
| LAV | HH | 74.7 | 66.9 | 0.47 | 18.0 | 90.2 |
| LAV | HL | 78.0 | 72.6 | 0.44 | 18.0 | 86.1 |
| LAV | LL | 57.4 | 53.5 | 0.36 | 13.7 | 64.3 |
| MON | HH | 76.6 | 68.3 | 0.33 | 24.8 | 56.6 |
| MON | HL | 64.8 | 57.2 | 0.30 | 19.8 | 49.0 |
| MON | LL | 51.0 | 51.4 | 0.23 | 14.1 | 45.3 |
| RMBL | HH | 77.0 | 28.4 | 0.14 | 13.6 | NA |
| RMBL | HL | 53.3 | 13.8 | 0.11 | 13.0 | NA |
| RMBL | LL | 67.6 | 1.0 | 0.30 | 13.5 | NA |
| SKJ | HH | 36.9 | 37.6 | 0.45 | 15.1 | 69.4 |
| SKJ | HL | 20.1 | 21.6 | 0.42 | 14.8 | 69.7 |
| SKJ | LL | 44.1 | 47.3 | 0.41 | 14.3 | 61.7 |
| ULV | HH | 81.5 | 54.4 | 0.43 | 15.2 | 73.1 |
| ULV | HL | 67.5 | 42.2 | 0.41 | 15.9 | 76.6 |
| ULV | LL | 60.1 | 22.8 | 0.38 | 15.2 | 71.0 |

**Table S6.** Mean values and standard deviation (s.d.) for variables that describe the microbial communities. The number of experimental replicates is indicated in column “n”. Abbreviations: HH = high soil at high elevation; LL = low soil at low elevation; HL = high soil at low elevation (i.e. transplanted soil). Values for fungi and bacteria are multidimensional scaling axe values based on individual NMDS for each experiment (see methods section). Site abbreviations are listed in Table 1.

| Site | n | Treat. | CUE | | specG | | Fungi MDS1 | | Fungi MDS2 | | Bacteria MDS1 | | Bacteria MDS2 | |
|---|---|---|---|---|---|---|---|---|---|---|---|---|---|---|
| | | | - | | % of MBC $d^{-1}$ | | - | | - | | - | | - | |
| | | | mean | s.d. | mean | s.d. | mean | s.d. | mean | s.d. | mean | s.d. | mean | s.d. |
| ARZ | 7 | HH | 0.24 | 0.11 | 0.74 | 0.17 | 0.08 | 0.51 | -0.42 | 0.12 | -0.26 | 0.39 | -0.19 | 0.09 |
| ARZ | 7 | HL | 0.23 | 0.06 | 0.57 | 0.07 | -0.23 | 0.36 | -0.05 | 0.27 | 0.01 | 0.50 | -0.27 | 0.19 |
| ARZ | 7 | LL | 0.08 | 0.03 | 1.09 | 0.21 | 0.15 | 0.58 | 0.47 | 0.24 | 0.25 | 0.52 | 0.47 | 0.15 |
| CAL | 8 | HH | 0.24 | 0.02 | 0.87 | 0.17 | -2.20 | 1.69 | -0.12 | 1.01 | -0.72 | 0.36 | 0.09 | 0.68 |
| CAL | 8 | HL | 0.23 | 0.04 | 0.94 | 0.27 | -1.79 | 2.57 | 0.73 | 1.72 | -0.45 | 0.27 | -0.28 | 0.65 |
| CAL | 8 | LL | 0.25 | 0.07 | 0.60 | 0.13 | 3.99 | 0.36 | -0.60 | 0.42 | 1.17 | 0.09 | 0.19 | 0.12 |
| FRA | 8 | HH | 0.36 | 0.04 | 2.12 | 0.72 | -0.25 | 0.04 | 0.02 | 0.28 | -0.47 | 0.56 | -0.41 | 1.00 |
| FRA | 8 | HL | 0.30 | 0.05 | 1.81 | 0.33 | -0.06 | 0.14 | -0.10 | 0.24 | -0.56 | 0.57 | 0.09 | 0.26 |
| FRA | 8 | LL | 0.31 | 0.02 | 1.55 | 0.31 | 0.32 | 0.11 | 0.08 | 0.13 | 0.94 | 0.27 | 0.19 | 0.16 |
| GER | 8 | HH | 0.24 | 0.03 | 1.28 | 0.19 | -1.00 | 0.23 | 0.10 | 0.71 | -0.51 | 0.13 | -0.09 | 0.45 |
| GER | 8 | HL | 0.20 | 0.06 | 0.72 | 0.14 | 0.08 | 0.11 | -0.05 | 0.61 | 0.02 | 0.06 | 0.07 | 0.28 |
| GER | 8 | LL | 0.22 | 0.05 | 0.60 | 0.09 | 0.92 | 0.25 | -0.06 | 0.85 | 0.49 | 0.13 | 0.02 | 0.40 |
| ITA | 3 | HH | 0.22 | 0.01 | 0.33 | 0.04 | -0.60 | 0.35 | -0.28 | 0.47 | -0.57 | 0.00 | -0.03 | 0.00 |
| ITA | 3 | HL | 0.27 | 0.03 | 0.68 | 0.12 | 0.60 | 0.26 | -0.08 | 0.24 | 0.16 | 0.00 | 0.04 | 0.00 |
| ITA | 3 | LL | 0.27 | 0.04 | 0.64 | 0.08 | -0.01 | 0.27 | 0.36 | 0.25 | 0.40 | 0.42 | -0.01 | 0.07 |
| LAU | 8 | HH | 0.34 | 0.04 | 1.02 | 0.11 | -0.30 | 0.14 | 0.02 | 0.31 | 0.16 | 0.62 | 0.30 | 0.31 |
| LAU | 8 | HL | 0.31 | 0.04 | 1.36 | 0.27 | -0.24 | 0.16 | -0.04 | 0.17 | 0.27 | 0.51 | 0.25 | 0.33 |
| LAU | 8 | LL | 0.22 | 0.03 | 0.66 | 0.18 | 0.55 | 0.18 | 0.07 | 0.20 | -0.49 | 0.57 | -0.62 | 0.26 |
| LAV | 8 | HH | 0.30 | 0.05 | 1.42 | 0.43 | -0.33 | 0.14 | -0.13 | 0.18 | -0.38 | 0.08 | -0.06 | 0.13 |
| LAV | 8 | HL | 0.28 | 0.02 | 1.68 | 0.45 | -0.21 | 0.19 | 0.07 | 0.36 | -0.29 | 0.13 | 0.09 | 0.26 |
| LAV | 8 | LL | 0.31 | 0.04 | 1.23 | 0.16 | 0.54 | 0.10 | 0.07 | 0.19 | 0.67 | 0.10 | -0.03 | 0.06 |
| MON | 8 | HH | 0.15 | 0.03 | 1.42 | 0.52 | -0.79 | 0.31 | 0.03 | 0.33 | -0.20 | 0.70 | -0.41 | 0.24 |
| MON | 8 | HL | 0.16 | 0.05 | 0.87 | 0.32 | 0.01 | 0.32 | -0.28 | 0.31 | -0.10 | 0.66 | 0.05 | 0.26 |
| MON | 8 | LL | 0.20 | 0.05 | 0.79 | 0.31 | 0.78 | 0.42 | 0.25 | 0.40 | 0.29 | 0.80 | 0.37 | 0.19 |
| RMBL | 5 | HH | 0.24 | 0.05 | 2.10 | 0.54 | 0.12 | 0.49 | -0.43 | 0.26 | -0.27 | 0.54 | -0.10 | 0.11 |
| RMBL | 5 | HL | 0.08 | 0.05 | 1.90 | 0.42 | -0.14 | 0.89 | -0.30 | 0.23 | 0.32 | 0.76 | -0.12 | 0.14 |
| RMBL | 4 | LL | 0.14 | 0.06 | 2.25 | 0.26 | 0.03 | 1.10 | 0.91 | 0.22 | -0.07 | 0.43 | 0.28 | 0.12 |
| SKJ | 4 | HH | 0.15 | 0.05 | 1.10 | 0.13 | -0.39 | 0.16 | -0.02 | 0.35 | -0.44 | 0.63 | 0.33 | 0.36 |
| SKJ | 5 | HL | 0.23 | 0.05 | 1.02 | 0.14 | 0.10 | 0.09 | 0.01 | 0.29 | -0.05 | 0.52 | -0.08 | 0.06 |
| SKJ | 5 | LL | 0.15 | 0.07 | 0.82 | 0.13 | 0.21 | 0.09 | 0.01 | 0.18 | 0.40 | 0.72 | -0.19 | 0.13 |
| ULV | 5 | HH | 0.24 | 0.06 | 1.26 | 0.17 | 0.10 | 0.13 | -0.16 | 0.06 | 0.30 | 0.43 | -0.24 | 0.14 |
| ULV | 5 | HL | 0.18 | 0.03 | 1.42 | 0.28 | 0.10 | 0.30 | 0.08 | 0.21 | 0.02 | 0.43 | 0.14 | 0.33 |
| ULV | 5 | LL | 0.18 | 0.05 | 1.25 | 0.25 | -0.20 | 0.15 | 0.08 | 0.18 | -0.32 | 0.47 | 0.10 | 0.10 |

**Table S7.** Mean values for variables that describe soil physicochemistry. For standard deviations of analytical replicates of the measurements, please see Table S2. Abbreviations: HH = high soil at high elevation; LL = low soil at low elevation; HL = high soil at low elevation (i.e. transplanted soil). Site abbreviations are listed in Table 1.

| Site | Treat. | Clay | Median particle diameter | Organo-metallic complexes | Metal oxides | Ca | Soil pH |
|---|---|---|---|---|---|---|---|
| | | **%** | **µm** | **g Al + Fe $kg^{-1}$** | **g Al + Fe $kg^{-1}$** | **g Ca $kg^{-1}$** | **-** |
| ARZ | HH | 11.5 | 14.9 | 3.08 | 13.11 | 3.63 | 6.20 |
| ARZ | HL | 12.5 | 13.9 | 2.77 | 11.76 | 3.17 | 6.36 |
| ARZ | LL | 9.5 | 31.6 | 0.46 | 5.37 | 1.48 | 6.57 |
| CAL | HH | 3.3 | 60.1 | 5.16 | 9.78 | 4.73 | 6.18 |
| CAL | HL | 3.3 | 65.1 | 4.73 | 9.25 | 4.75 | 6.34 |
| CAL | LL | 1.6 | 62.9 | 2.73 | 4.93 | 11.36 | 6.54 |
| FRA | HH | 7.4 | 18.6 | 5.73 | 8.25 | 1.73 | 5.54 |
| FRA | HL | 6.7 | 21.8 | 4.26 | 7.58 | 3.28 | 5.74 |
| FRA | LL | 6.6 | 18.4 | 2.12 | 4.81 | 3.65 | 6.04 |
| GER | HH | 2.0 | 79.6 | 2.84 | 5.42 | 8.22 | 6.81 |
| GER | HL | 4.0 | 26.9 | 2.16 | 6.49 | 8.39 | 7.20 |
| GER | LL | 4.9 | 17.0 | 2.76 | 7.99 | 9.10 | 7.16 |
| ITA | HH | 3.1 | 28.9 | 2.41 | 3.24 | 3.84 | 6.17 |
| ITA | HL | 3.3 | 24.8 | 0.71 | 1.85 | 2.63 | 6.33 |
| ITA | LL | 3.0 | 29.3 | 0.87 | 2.14 | 2.88 | 6.30 |
| LAU | HH | 4.3 | 63.5 | 5.55 | 4.70 | NA | 5.36 |
| LAU | HL | 3.9 | 70.8 | 5.28 | 5.30 | NA | 5.31 |
| LAU | LL | 8.6 | 16.8 | 3.35 | 4.62 | NA | 6.05 |
| LAV | HH | 1.7 | 92.9 | 2.88 | 3.23 | 5.56 | 6.50 |
| LAV | HL | 2.0 | 100.8 | 2.36 | 3.09 | 6.17 | 6.48 |
| LAV | LL | 2.9 | 52.7 | 2.45 | 3.67 | 4.74 | 6.76 |
| MON | HH | 5.7 | 95.1 | 1.79 | 2.63 | 4.73 | 6.36 |
| MON | HL | 8.5 | 44.2 | 1.35 | 3.52 | 4.20 | 6.51 |
| MON | LL | 11.0 | 21.0 | 1.09 | 4.25 | 4.15 | 6.58 |
| RMBL | HH | 11.5 | 19.9 | 1.53 | 6.28 | 2.30 | 6.32 |
| RMBL | HL | 10.7 | 19.0 | 1.65 | 6.76 | 1.74 | 6.26 |
| RMBL | LL | 6.4 | 27.5 | 1.62 | 3.27 | 2.37 | 6.25 |
| SKJ | HH | 1.2 | 48.4 | 1.20 | 1.65 | 1.63 | 6.03 |
| SKJ | HL | 1.8 | 35.8 | 4.65 | 5.25 | 1.52 | 5.98 |
| SKJ | LL | 1.9 | 41.9 | 5.81 | 7.15 | 1.89 | 6.02 |
| ULV | HH | 0.9 | 132.0 | 3.38 | 4.49 | 3.82 | 5.84 |
| ULV | HL | 1.6 | 95.9 | 3.49 | 5.02 | 2.69 | 5.76 |
| ULV | LL | 2.3 | 95.6 | 4.54 | 7.23 | 1.93 | 5.84 |

**Table S8.** Values of elevational difference (ED) and convergence for all variable x experiment combinations. For variables which were bootstrapped, mean and standard deviation (SD) are given. For variables which were not bootstrapped, SD values are NA, and “mean” is not a mean, but *the* value. All values are percentages, for more details please see the method section. Site abbreviations are listed in Table 1.

| | CAL | | | | LAV | | | | RMBL | | | | GER | | | |
|---|---|---|---|---|---|---|---|---|---|---|---|---|---|---|---|---|
| | Convergence | | ED | | Convergence | | ED | | Convergence | | ED | | Convergence | | ED | |
| | mean | SD | mean | SD | mean | SD | mean | SD | mean | SD | mean | SD | mean | SD | mean | SD |
| Total organic C | -7.3 | 9.2 | 49.8 | 6.6 | -6.0 | 28.4 | -38.5 | 9.3 | -87.8 | 122.0 | 30.7 | 37.1 | 78.9 | 17.1 | -41.9 | 4.4 |
| Total N | -3.9 | 11.0 | 42.0 | 8.7 | -14.6 | 36.8 | -19.1 | 8.9 | -54.4 | 90.6 | 29.6 | 28.3 | 97.5 | 19.1 | -31.3 | 4.4 |
| Extractable organic C | 11.2 | 92.0 | 21.9 | 19.5 | 609.1 | 218.7 | 8.9 | 26.3 | 88.4 | 15.3 | 195.9 | 72.0 | 734.2 | 337.8 | -3.5 | 8.8 |
| Extractable N | 37.3 | 52.1 | 19.8 | 9.7 | 11.6 | 67.5 | -40.2 | 21.7 | -9.4 | 52.5 | 56.4 | 36.2 | 39.5 | 35.6 | 125.5 | 35.9 |
| Microbial C | 144.7 | 119.0 | -5.8 | 7.3 | -74.3 | 57.1 | -16.1 | 7.7 | 181.2 | 52.5 | -37.3 | 17.2 | 111.5 | 42.0 | -30.6 | 7.3 |
| Microbial N | 100.9 | 48.1 | -15.2 | 8.7 | -169.3 | 75.0 | -17.0 | 11.9 | 84.7 | 64.5 | -26.8 | 22.5 | 51.3 | 112.1 | 35.0 | 11.5 |
| Absolute respiration | -16.2 | 32.4 | -36.5 | 6.1 | -148.0 | 65.6 | -30.5 | 8.3 | -13.5 | 116.5 | 33.4 | 37.1 | 84.5 | 12.3 | -64.8 | 3.6 |
| Absolute growth | 1.5 | 40.3 | -34.4 | 7.4 | -92.4 | 70.2 | -28.0 | 12.8 | 203.0 | 47.0 | -32.7 | 15.8 | 91.9 | 19.9 | -67.1 | 5.3 |
| Unprotected C | 12.6 | NA | 62.8 | NA | -19.1 | NA | -23.2 | NA | 252.1 | NA | -12.2 | NA | 19.8 | NA | -32.6 | NA |
| Unprotected N | 24.4 | NA | 65.0 | NA | -42.5 | NA | -20.0 | NA | 53.3 | NA | -96.5 | NA | 28.4 | NA | -34.2 | NA |
| RockEval I-Index | 50.1 | NA | -15.2 | NA | 21.9 | NA | -23.5 | NA | -20.6 | NA | 114.3 | NA | 51.8 | NA | -28.5 | NA |
| Bulk C:N | -28.4 | NA | 6.3 | NA | -0.1 | NA | -24.0 | NA | 925.3 | NA | -0.4 | NA | 22.2 | NA | -15.5 | NA |
| Percentage aliphatic | -2.5 | NA | 40.1 | NA | 16.0 | NA | -28.7 | NA | NA | NA | NA | NA | -33.7 | NA | -14.2 | NA |
| Bacteria MDS1 | 14.5 | 9.9 | -268.7 | 40.7 | 8.8 | 6.1 | -276.0 | 17.3 | 296.0 | 222.4 | -76.5 | 249.7 | 53.3 | 5.6 | -196.1 | 14.6 |
| Bacteria MDS2 | -416.9 | 429.6 | -19.9 | 1114.2 | 490.0 | 402.0 | -43.5 | 923.4 | -6.2 | 22.7 | -69.1 | 2318.5 | 132.1 | 197.0 | -12.8 | 2172.4 |
| Fungi MDS1 | 7.2 | 21.3 | -299.3 | 56.2 | 14.3 | 10.7 | -267.8 | 31.9 | 298.4 | 595.8 | -10.2 | 2589.5 | 56.3 | 5.7 | -193.3 | 14.3 |
| Fungi MDS2 | -179.6 | 173.6 | -220.2 | 3894.1 | 98.0 | 82.5 | -173.1 | 414.6 | 10.1 | 13.7 | -334.8 | 96.1 | 90.4 | 253.7 | -77.2 | 924.6 |
| Carbon use efficiency | -60.5 | 168.9 | 5.0 | 12.7 | -139.5 | 182.1 | 4.2 | 8.4 | 157.2 | 37.2 | -41.8 | 15.0 | 292.3 | 213.2 | -4.9 | 10.9 |
| Specific growth | -29.3 | 52.1 | -29.7 | 8.9 | -127.5 | 135.2 | -12.7 | 11.5 | -135.2 | 243.1 | 8.8 | 15.9 | 83.1 | 14.4 | -53.0 | 4.1 |
| Soil pH | 44.8 | NA | 5.9 | NA | -9.5 | NA | 4.0 | NA | 85.7 | NA | -1.1 | NA | 110.7 | NA | 5.1 | NA |
| Clay | 2.5 | NA | -50.5 | NA | 23.1 | NA | 74.4 | NA | 15.8 | NA | -44.6 | NA | 69.5 | NA | 146.9 | NA |
| Median particle diameter | 180.0 | NA | 4.6 | NA | -19.7 | NA | -43.3 | NA | -12.4 | NA | 38.3 | NA | 84.3 | NA | -78.6 | NA |
| Organo-metallic complexes | 17.7 | NA | -47.1 | NA | 120.9 | NA | -14.9 | NA | 133.3 | NA | 5.9 | NA | 850.0 | NA | -2.8 | NA |
| Metal oxides | 10.9 | NA | -49.6 | NA | -31.8 | NA | 13.6 | NA | -15.9 | NA | -47.9 | NA | 41.6 | NA | 47.4 | NA |
| Ca | 0.4 | NA | 140.4 | NA | -74.2 | NA | -14.7 | NA | -795.2 | NA | 3.0 | NA | 19.7 | NA | 10.7 | NA |

**Table S8 cont.**

| | FRA | | | | MON | | | | ITA | | | | LAU | | | |
|---|---|---|---|---|---|---|---|---|---|---|---|---|---|---|---|---|
| | Convergence | | ED | | Convergence | | ED | | Convergence | | ED | | Convergence | | ED | |
| | mean | SD | mean | SD | mean | SD | mean | SD | mean | SD | mean | SD | mean | SD | mean | SD |
| Total organic C | -5.6 | 16.7 | -38.9 | 3.6 | 27.3 | 57.9 | -21.5 | 11.0 | 160.6 | 39.3 | -23.9 | 15.8 | -53.3 | 39.4 | -36.5 | 8.8 |
| Total N | 9.7 | 11.7 | -30.6 | 2.7 | 48.8 | 22.8 | 36.4 | 12.6 | 153.8 | 32.2 | -24.7 | 14.1 | -47.2 | 43.2 | -28.1 | 8.9 |
| Extractable organic C | 32.5 | 31.0 | -60.0 | 8.4 | 880.7 | 306.4 | -2.1 | 25.8 | 130.2 | 32.6 | -38.2 | 12.1 | -7.2 | 17.4 | -62.6 | 3.7 |
| Extractable N | 17.4 | 32.6 | -49.2 | 7.7 | 99.1 | 46.5 | -36.3 | 20.1 | 122.3 | 47.8 | -35.7 | 8.6 | -27.1 | 30.9 | -68.6 | 6.7 |
| Microbial C | 40.9 | 26.2 | -46.5 | 6.1 | -33.5 | 130.8 | 8.8 | 16.5 | 117.3 | 38.2 | -40.8 | 14.1 | 5.7 | 29.3 | -55.5 | 8.9 |
| Microbial N | 43.7 | 27.1 | -47.1 | 5.9 | 148.4 | 242.0 | -4.8 | 17.2 | 88.2 | 23.0 | -43.2 | 8.8 | 17.0 | 29.2 | -50.7 | 10.0 |
| Absolute respiration | 27.2 | 17.0 | -54.3 | 5.4 | 80.3 | 45.1 | -58.0 | 13.2 | 130.5 | 123.6 | -12.5 | 25.7 | -105.8 | 53.0 | -47.5 | 11.3 |
| Absolute growth | 49.3 | 23.0 | -59.6 | 5.7 | 126.5 | 51.2 | -33.4 | 23.7 | -4.1 | 317.9 | 13.0 | 35.7 | -41.1 | 34.7 | -71.8 | 6.5 |
| Unprotected C | -166.7 | NA | 0.5 | NA | 46.1 | NA | -33.4 | NA | 72.2 | NA | 39.6 | NA | 116.1 | NA | 28.5 | NA |
| Unprotected N | -24.6 | NA | -95.7 | NA | 65.7 | NA | -24.7 | NA | 34.9 | NA | 127.7 | NA | -107.8 | NA | -39.1 | NA |
| RockEval I-Index | 40.9 | NA | -7.1 | NA | 26.9 | NA | -31.9 | NA | 83.8 | NA | -5.6 | NA | -61.9 | NA | -6.9 | NA |
| Bulk C:N | -40.6 | NA | -12.3 | NA | 46.3 | NA | -43.0 | NA | -350.5 | NA | 0.4 | NA | -52.0 | NA | -10.9 | NA |
| Percentage aliphatic | -146.5 | NA | -5.6 | NA | 67.2 | NA | -20.1 | NA | -235.1 | NA | 1.8 | NA | 42.3 | NA | -7.5 | NA |
| Bacteria MDS1 | -6.5 | 30.4 | -579.3 | 599.0 | 24.1 | 83.9 | -223.3 | 1775.0 | 75.2 | 0.0 | -169.1 | 42.0 | -17.4 | 52.1 | -346.8 | 1874.2 |
| Bacteria MDS2 | 82.0 | 91.8 | 60.7 | 546.6 | 58.7 | 18.2 | -194.7 | 38.2 | 279.0 | 1.1 | -81.6 | 142.6 | 4.7 | 20.2 | -496.6 | 2386.0 |
| Fungi MDS1 | 31.0 | 13.0 | -231.2 | 25.5 | 50.8 | 11.8 | -200.2 | 29.9 | 201.3 | 42.8 | -98.6 | 33.5 | 7.4 | 10.5 | -290.3 | 49.4 |
| Fungi MDS2 | -221.1 | 354.4 | -74.1 | 308.3 | -131.7 | 82.3 | 70.1 | 3502.3 | 30.1 | 47.0 | -286.7 | 290.6 | -98.9 | 257.9 | -131.2 | 896.6 |
| Carbon use efficiency | 137.0 | 73.0 | -12.8 | 6.3 | 12.4 | 54.6 | 29.5 | 17.1 | 109.1 | 37.2 | 22.9 | 11.5 | 25.2 | 22.1 | -34.7 | 5.5 |
| Specific growth | 59.2 | 71.6 | -25.6 | 14.6 | 87.1 | 39.8 | -43.7 | 12.0 | 113.8 | 23.9 | 92.7 | 20.3 | -99.1 | 35.3 | -34.4 | 8.1 |
| Soil pH | 40.0 | NA | 9.0 | NA | 70.6 | NA | 3.3 | NA | 125.0 | NA | 2.2 | NA | -7.3 | NA | 12.8 | NA |
| Clay | 94.3 | NA | -10.8 | NA | 52.4 | NA | 92.1 | NA | -148.3 | NA | -3.9 | NA | -9.6 | NA | 99.7 | NA |
| Median particle diameter | -1203.3 | NA | -1.4 | NA | 68.7 | NA | -77.9 | NA | -976.3 | NA | 1.4 | NA | -15.8 | NA | -73.5 | NA |
| Organo-metallic complexes | 40.7 | NA | -63.0 | NA | 62.9 | NA | -39.1 | NA | 110.4 | NA | -63.9 | NA | 12.3 | NA | -39.6 | NA |
| Metal oxides | 19.5 | NA | -41.7 | NA | 54.9 | NA | 61.6 | NA | 126.4 | NA | -34.0 | NA | -750.0 | NA | -1.7 | NA |
| Ca | 80.8 | NA | 111.2 | NA | 91.7 | NA | -12.3 | NA | 125.9 | NA | -25.0 | NA | NA | NA | NA | NA |

**Table S8 cont.**

| | SKJ | | | | ULV | | | | ARZ | | | |
|---|---|---|---|---|---|---|---|---|---|---|---|---|
| | Convergence | | ED | | Convergence | | ED | | Convergence | | ED | |
| | mean | SD | mean | SD | mean | SD | mean | SD | mean | SD | mean | SD |
| Total organic C | 53.3 | 28.7 | 57.4 | 30.7 | 60.5 | 40.8 | -33.5 | 12.4 | 20.0 | 5.7 | -65.2 | 2.9 |
| Total N | 51.9 | 22.1 | 65.5 | 24.3 | 68.4 | 33.4 | -33.7 | 11.5 | 21.2 | 5.1 | -65.5 | 2.9 |
| Extractable organic C | 171.3 | 36.5 | 60.2 | 38.1 | 89.5 | 46.6 | -35.3 | 12.8 | -22.2 | 12.0 | 109.0 | 24.9 |
| Extractable N | 230.5 | 197.3 | 13.4 | 14.2 | 104.6 | 57.5 | -51.0 | 26.3 | 8.1 | 44.1 | -53.2 | 6.5 |
| Microbial C | 290.4 | 142.1 | 18.5 | 38.8 | 85.0 | 40.4 | -53.1 | 13.7 | 14.2 | 34.3 | -92.9 | 2.3 |
| Microbial N | 68.0 | 32.6 | 39.0 | 10.4 | 83.9 | 38.1 | -49.3 | 9.6 | -25.5 | 50.4 | NA | NA |
| Absolute respiration | 90.8 | 106.2 | -21.1 | 22.8 | 43.8 | 62.8 | -35.7 | 11.6 | 32.0 | 32.7 | -59.8 | 8.8 |
| Absolute growth | -545.6 | 241.3 | -7.0 | 38.5 | 71.5 | 58.2 | -55.0 | 14.1 | 39.7 | 38.6 | -89.4 | 4.3 |
| Unprotected C | -233.3 | NA | 19.5 | NA | 65.4 | NA | -26.3 | NA | 31.1 | NA | -21.2 | NA |
| Unprotected N | -164.9 | NA | 25.8 | NA | 38.6 | NA | -58.1 | NA | -0.8 | NA | 22.5 | NA |
| RockEval I-Index | 78.9 | NA | -9.2 | NA | 48.4 | NA | -12.8 | NA | 11.2 | NA | 223.0 | NA |
| Bulk C:N | 31.2 | NA | -5.3 | NA | 1131.5 | NA | 0.4 | NA | 66.0 | NA | 1.4 | NA |
| Percentage aliphatic | -3.1 | NA | -11.1 | NA | -158.3 | NA | -3.0 | NA | 39.9 | NA | -27.1 | NA |
| Bacteria MDS1 | 45.4 | 60.5 | -62.7 | 505.2 | 41.5 | 51.2 | -180.7 | 272.7 | 53.9 | 56.0 | -172.2 | 155.2 |
| Bacteria MDS2 | 79.3 | 44.3 | -171.4 | 131.1 | 111.1 | 57.5 | -145.2 | 29.1 | -12.2 | 15.1 | -351.0 | 62.9 |
| Fungi MDS1 | 82.0 | 18.7 | -158.3 | 22.1 | -4.6 | 57.8 | 198.8 | 5211.9 | -487.3 | 456.1 | 992.0 | 21159.9 |
| Fungi MDS2 | 102.3 | 1058.8 | -94.4 | 137.6 | 101.2 | 46.4 | -150.0 | 61.3 | 41.8 | 15.1 | -212.9 | 31.3 |
| Carbon use efficiency | 2484.3 | 1305.2 | 7.7 | 41.0 | 96.0 | 58.0 | -23.8 | 15.0 | 4.5 | 38.0 | -63.9 | 10.7 |
| Specific growth | 28.3 | 41.8 | -25.6 | 8.7 | -1442.7 | 1547.8 | -0.9 | 12.0 | -49.6 | 24.3 | 47.9 | 20.9 |
| Soil pH | 900.0 | NA | -0.1 | NA | NA | NA | 0.0 | NA | 42.3 | NA | 6.0 | NA |
| Clay | 93.2 | NA | 55.6 | NA | 50.8 | NA | 145.2 | NA | -51.5 | NA | -17.2 | NA |
| Median particle diameter | 195.0 | NA | -13.4 | NA | 99.3 | NA | -27.5 | NA | -5.7 | NA | 112.4 | NA |
| Organo-metallic complexes | 74.8 | NA | 384.2 | NA | 9.5 | NA | 34.3 | NA | 11.8 | NA | -85.1 | NA |
| Metal oxides | 65.5 | NA | 333.3 | NA | 19.3 | NA | 61.0 | NA | 17.4 | NA | -59.0 | NA |
| Ca | -40.6 | NA | 16.1 | NA | 59.8 | NA | -49.6 | NA | 21.3 | NA | -59.1 | NA |

**Table S9.** Summary of Spearman`s correlation analysis to test if starting conditions and environmental setting explain convergence for the four functional dimensions. Shown are Spearman’s rho and the q-value (i.e. P, corrected for the repeated testing false discovery rate by the Benjamini-Hochberg method). None of the tested relationships were significant (q-value < 0.05).

| | OM Dynamics | | OM Characteristics | | Microbial Community | | Soil Physicochemistry | |
|---|---|---|---|---|---|---|---|---|
| | **rho** | **q value** | **rho** | **q value** | **rho** | **q value** | **rho** | **q value** |
| **OM Dynamics PC1** | 0.01 | 0.979 | 0.17 | 0.856 | 0.13 | 0.811 | 0.10 | 0.851 |
| **OM Characteristics PC1** | -0.04 | 0.979 | 0.43 | 0.596 | 0.13 | 0.811 | -0.09 | 0.851 |
| **OM Characteristics PC2** | 0.35 | 0.802 | 0.03 | 0.937 | 0.57 | 0.306 | 0.31 | 0.847 |
| **OM Characteristics PC3** | 0.14 | 0.979 | -0.07 | 0.918 | 0.22 | 0.808 | 0.25 | 0.847 |
| **Microbial Community PC1** | -0.16 | 0.979 | -0.63 | 0.544 | 0.10 | 0.811 | -0.01 | 0.979 |
| **Microbial Community PC2** | -0.11 | 0.979 | -0.06 | 0.918 | -0.28 | 0.802 | -0.24 | 0.847 |
| **Microbial Community PC3** | -0.59 | 0.415 | -0.45 | 0.596 | -0.65 | 0.224 | -0.71 | 0.204 |
| **Microbial Community PC4** | 0.10 | 0.979 | 0.35 | 0.596 | -0.08 | 0.811 | 0.19 | 0.851 |
| **Soil Physicochemistry PC1** | 0.29 | 0.802 | 0.51 | 0.596 | 0.75 | 0.118 | 0.36 | 0.847 |
| **Soil Physicochemistry PC2** | 0.05 | 0.979 | 0.36 | 0.596 | 0.08 | 0.811 | 0.14 | 0.851 |
| **Soil Physicochemistry PC3** | -0.54 | 0.415 | 0.06 | 0.918 | -0.47 | 0.497 | -0.25 | 0.847 |
| **Experimental Setting PC1** | 0.35 | 0.802 | 0.40 | 0.596 | -0.30 | 0.802 | 0.14 | 0.851 |
| **Experimental Setting PC2** | -0.28 | 0.802 | -0.30 | 0.648 | -0.30 | 0.802 | -0.42 | 0.847 |
| **Experimental Setting PC3** | 0.58 | 0.415 | -0.20 | 0.856 | 0.25 | 0.808 | 0.42 | 0.847 |

**Table S10.** Loadings of the retained principal components (PCs) which describe the environmental setting at high elevation sites and the experimental parameters. These PCs were used to explain responses of soil properties to experimental climate change. Loadings > 0.5 are highlighted in light blue, and loadings < -0.5 in light red. In panel (c), the relative abundances of dominant fungal (“F_”) and bacterial (“B_”) phyla were used as input variables into PCA (methods see Information S2). Proportion var. = Proportion of variance explained by the PC. MST = mean summer temperature; MWB = mean water balance.

**(a) OM Dynamics**

| | PC1 |
|---|---|
| **Proportion var.** | 0.66 |
| **TOC** | 0.87 |
| **TN** | 0.89 |
| **extrOC** | 0.72 |
| **extrN** | 0.46 |
| **Cmic** | 0.93 |
| **Nmic** | 0.87 |
| **absR** | 0.82 |
| **absG** | 0.87 |

**(b) OM Characteristics**

| | PC1 | PC2 | PC3 |
|---|---|---|---|
| **Proportion var.** | 0.42 | 0.27 | 0.19 |
| $C_{unprot.}$ | 0.80 | 0.17 | -0.28 |
| $N_{unprot.}$ | 0.87 | -0.08 | -0.17 |
| **I-Index** | 0.11 | 0.67 | 0.72 |
| **bulk C:N** | 0.81 | -0.30 | 0.41 |
| **%aliphatic** | 0.11 | 0.89 | -0.36 |

**(c) Microbial community**

| | PC1 | PC2 | PC3 | PC4 |
|---|---|---|---|---|
| **Proportion var.** | 0.25 | 0.19 | 0.13 | 0.12 |
| **CUE** | 0.41 | 0.37 | 0.60 | 0.08 |
| **Spec. growth** | -0.17 | 0.03 | 0.53 | -0.57 |
| **F_Ascomycota** | -0.39 | 0.81 | -0.18 | -0.18 |
| **F_Basidiomycota** | 0.39 | -0.85 | 0.28 | -0.02 |
| **F_Mortierellomycota** | -0.25 | 0.46 | -0.23 | 0.53 |
| **B_Acidobacteriota** | 0.52 | -0.10 | -0.40 | -0.55 |
| **B_Actinobacteriota** | 0.35 | 0.60 | 0.28 | 0.24 |
| **B_Bacteroidota** | -0.83 | -0.11 | 0.37 | 0.02 |
| **B_Chloroflexi** | 0.66 | 0.41 | -0.21 | -0.30 |
| **B_Firmicutes** | 0.12 | -0.13 | 0.13 | 0.58 |
| **B_Myxococcota** | -0.32 | -0.42 | -0.46 | 0.38 |
| **B_Planctomycetota** | 0.49 | -0.18 | -0.49 | -0.01 |
| **B_Proteobacteria** | -0.77 | -0.29 | 0.03 | -0.31 |
| **B_Verrucomicrobiota** | 0.72 | -0.22 | 0.36 | 0.26 |

**(d) Soil physicochemistry**

| | PC1 | PC2 | PC3 |
|---|---|---|---|
| **Proportion var.** | 0.44 | 0.26 | 0.21 |
| **Clay** | -0.76 | 0.53 | -0.03 |
| **Median particle diameter** | 0.78 | -0.38 | 0.18 |
| **Organo-metallic complexes** | -0.44 | -0.61 | 0.63 |
| **Metal oxides** | -0.69 | 0.29 | 0.60 |
| **Ca** | 0.68 | 0.27 | 0.65 |
| **Soil pH** | 0.58 | 0.78 | 0.15 |

**(e) Experimental setting**

| | PC1 | PC2 | PC3 |
|---|---|---|---|
| **Proportion var.** | 0.42 | 0.27 | 0.19 |
| **Plot size** | -0.67 | 0.34 | -0.49 |
| **Duration** | 0.67 | -0.58 | 0.15 |
| **MST (high site)** | 0.83 | -0.32 | -0.27 |
| **MWB (high site)** | -0.51 | -0.01 | 0.82 |
| **ΔMST** | 0.76 | 0.57 | 0.22 |
| **ΔMWB** | 0.63 | 0.72 | 0.06 |

**Table S11.** Summary of the analysis of colonizing and locally extinct bacterial amplicon sequencing variants (ASVs). Sites are sorted by experiment duration, and experiment abbreviations are listed in Table 1. Abbreviations: HH = high elevation control; HL = transplanted turfs; Rel. abundance = relative abundance.

| | | Total | | Colonizing ASVs | | | Locally extinct ASVs | | |
|---|---|---|---|---|---|---|---|---|---|
| **Experiment** | **Duration (years)** | **n ASVs HH** | **n ASVs HL** | **n ASVs in HL** | **% of total n ASVs in HL** | **Rel. abundance (%) in HL** | **n ASVs in HL** | **% of total n ASVs in HL** | **Rel. abundance (%) in HL** |
| **RMBL** | 1 | 3854 | 3580 | 437 | 12.2 | 3.2 | 1356 | 35.2 | 8.7 |
| **LAU** | 2 | 2661 | 2627 | 373 | 14.2 | 2.4 | 852 | 32.0 | 4.2 |
| **LAV** | 2 | 3926 | 4501 | 678 | 15.1 | 3.3 | 741 | 18.9 | 3.3 |
| **FRA** | 4 | 2568 | 3903 | 1381 | 35.4 | 12.2 | 673 | 26.2 | 7.5 |
| **GER** | 5 | 4697 | 4189 | 688 | 16.4 | 6.2 | 1565 | 33.3 | 8.8 |
| **MON** | 5 | 4522 | 5034 | 939 | 18.7 | 7.4 | 1101 | 24.3 | 6.3 |
| **CAL** | 6 | 4261 | 4210 | 484 | 11.5 | 2.5 | 1234 | 29.0 | 4.5 |
| **ITA** | 8 | 2887 | 2969 | 775 | 26.1 | 19.4 | 1198 | 41.5 | 18.5 |
| **SKJ** | 9 | 3428 | 3399 | 645 | 19.0 | 8.8 | 1147 | 33.5 | 11.5 |
| **ULV** | 9 | 3763 | 3209 | 406 | 12.7 | 4.5 | 1451 | 38.6 | 9.9 |
| **ARZ** | 16 | 3826 | 3659 | 206 | 5.6 | 1.8 | 1072 | 28.0 | 7.7 |

**Table S12.** Summary of the analysis of colonizing and locally extinct fungal amplicon sequencing variants (ASVs). Sites are sorted by experiment duration, and experiment abbreviations are listed in Table 1. Abbreviations: HH = high elevation control; HL = transplanted turfs; Rel. abundance = relative abundance.

| | | Total | | Colonizing ASVs | | | Locally extinct ASVs | | |
|---|---|---|---|---|---|---|---|---|---|
| **Experiment** | **Duration (years)** | **n ASVs HH** | **n ASVs HL** | **n ASVs in HL** | **% of total n ASVs in HL** | **Rel. abundance (%) in HL** | **n ASVs in HL** | **% of total n ASVs in HL** | **Rel. abundance (%) in HL** |
| **RMBL** | 1 | 536 | 535 | 75 | 14.0 | 3.7 | 183 | 34.1 | 19.6 |
| **LAU** | 2 | 430 | 430 | 47 | 10.9 | 6.8 | 131 | 30.5 | 13.8 |
| **LAV** | 2 | 766 | 941 | 183 | 19.4 | 7.3 | 230 | 30.0 | 24.8 |
| **FRA** | 4 | 554 | 817 | 308 | 37.7 | 15.6 | 214 | 38.6 | 34.5 |
| **GER** | 5 | 711 | 850 | 267 | 31.4 | 27.0 | 276 | 38.8 | 13.0 |
| **MON** | 5 | 697 | 797 | 236 | 29.6 | 11.7 | 236 | 33.9 | 9.4 |
| **CAL** | 6 | 801 | 773 | 88 | 11.4 | 10.2 | 299 | 37.3 | 35.7 |
| **ITA** | 8 | 386 | 468 | 121 | 25.9 | 31.7 | 143 | 37.0 | 35.6 |
| **SKJ** | 9 | 377 | 468 | 131 | 28.0 | 37.9 | 136 | 36.1 | 48.2 |
| **ULV** | 9 | 539 | 536 | 134 | 25.0 | 24.0 | 248 | 46.0 | 36.7 |
| **ARZ** | 16 | 565 | 560 | 141 | 25.2 | 26.9 | 244 | 43.2 | 14.8 |

**Table S13.** Summary of the mixed effects model to test for a relationship between the absolute values of convergence and the absolute values of elevational difference (ED), with experiments as random effects. Df = degrees of freedom.

| Response | Predictor | Slope | df | P | Marginal $R^2$ | Conditional $R^2$ |
| --- | --- | --- | --- | --- | --- | --- |
| Convergence | ED | -0.285 | 268.7 | 0.056 | 0.013 | 0.029 |
| ln(Convergence) | ED | -0.00197 | 263 | 0.012 | 0.020 | 0.163 |
| ln(Convergence) | ln(ED) | -0.398 | 262.3 | <0.001 | 0.164 | 0.288 |
